# US-Flexalign: a unified platform for flexible structure alignment of proteins and RNAs

**DOI:** 10.64898/2026.12.20.775544

**Authors:** Yunchi Zhu, Shizhao Yan, Xi Zhang, Yang Zhang, Chengxin Zhang

## Abstract

The rapid expansion of structural data in the post-AlphaFold era, coupled with intrinsic macromolecular flexibility, poses significant challenges for conventional rigid-body alignment methods to detect remote homologs across conformational shifts. This issue is particularly pronounced for RNAs and RNA-protein complexes, which generally demonstrate a greater level of flexibility compared to proteins. Here, we present US-Flexalign, the first universal platform for the flexible structural alignment of proteins and RNAs within a unified TM-score framework. US-Flexalign integrates an incremental rigid-body alignment algorithm for recursive hinge identification, followed by fragment-level realignment and fine-grained fragment chaining. Compared to the best aligners for protein and RNA, US-Flexalign achieves 3.4% to 53.3% higher accuracy than FATCAT and ARTEMIS while reducing runtime by over 75%. Moreover, US-Flexalign effectively detects elusive remote homologs and accommodates structural discontinuities in experimental models. Available both as a standalone tool at https://github.com/huiwenke/USFlexalign and as a new component of the US-align webserver at https://zhanggroup.org/US-Flexalign/, US-Flexalign provides a scalable solution for high-throughput macromolecular comparison.

## INTRODUCTION

The biological functions of proteins and RNAs are largely determined by their three-dimensional structures, which are intrinsically dynamic. Many macromolecules undergo substantial conformational shifts during functional cycles. For example, adenylate kinase converts ATP and AMP into ADP molecules by switching between the “open” and “closed” conformations (1). Such structural flexibility presents formidable challenges to conventional alignment algorithms founded on rigid-body assumptions. Amid the explosive growth of structural data in the post-AlphaFold era, scalable establishment of accurate, residue-level correspondences across large-scale conformational transitions has become a pressing priority in structural bioinformatics.

To overcome the limitations of rigid-body alignment, various flexible structure alignment tools have been developed. For proteins, the primary strategy involved alignment of short continuous rigid fragments excised from long chains, followed by the chaining of these aligned fragment pairs (AFPs) into full-length alignments. For example, FATCAT (2,3,4) formulates flexible alignment as a dynamic programming-based chaining process of AFPs while permitting localized twists. Extending this concept to multiple structure alignment, Matt (5) allows temporary local translations and rotations between aligned segments to accommodate subtle backbone distortions. Other approaches incorporate distinct mathematical frameworks or biological insights. For instance, FlexProt (6) employs geometric hashing to rapidly identify internal rigid fragments, subsequently applying graph-theoretical techniques to compute their optimal spatial arrangement. ICARUS pipeline (7) improves nonsequential alignment of proteins undergoing conformational changes by partitioning full length proteins into Protein Units (PUs) (8), i.e., super-secondary structures, and chaining PU-level alignments. Despite providing important foundations for flexible structure alignment, practical deployment of these approaches is often hindered by operational bottlenecks, such as high computational overhead on large structures, brittle handling of contemporary data formats, or cumbersome software dependency chains. Such limitations are equally pervasive in the RNA field, but they are compounded by an even deeper issue: the lag in underlying alignment methodologies. Currently, no standalone aligner performs flexible alignment with multiple hinges, including RMalign (9), RNAhugs (10) and ARTEMIS (11), while SupeRNAlign (12) is rendered unusable due to missing dependencies. Furthermore, since RNA structure repositories have historically remained much smaller than their protein counterparts, high-throughput methods optimized for computational scalability remain largely unexplored.

Here, we introduce US-Flexalign, the first universal platform for the flexible structure alignment of both proteins and RNAs under a unified TM-score scoring framework (12,14). To accommodate large conformational changes, it performs incremental rigid-body alignment of individual folding units and extends this procedure with an AFP-based strategy for robust residue correspondence identification. Compared with existing flexible alignment programs, US-Flexalign achieves substantially faster execution speed while consistently improving alignment accuracy, providing an efficient and practical solution for large-scale macromolecular structural comparison.

## MATERIAL AND METHODS

### Mathematical Definition of Template Modelling score (TM-score)

To quantify the similarity between a pair of protein structures, US-Flexalign uses the TM-score (15):

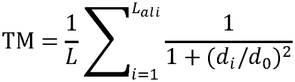

where *L* is the sequence length of the target protein, *L*_*ali*_ is the number of aligned residues and *d*_*i*_ is the distance between the Cα atoms of the *i*th aligned residue after TM-score-based flexible structure superimposition. The normalization factor *d*_0_ is a distance scale to ensure that the TM-score is independent of the protein length:

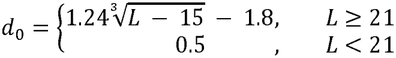

The definition of TM-score for nucleic acids is similar (16), except that *d*_*i*_ is calculated between C3′ atoms and that *d*_0_ is defined by:

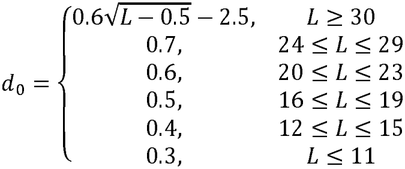

### Incremental Rigid-body Alignment Algorithm

US-Flexalign implements an incremental rigid-body alignment algorithm (US-Flexalign-IA) to recursively partition structures into flexible fragments through a five-step iterative procedure (**Figure 1**):

**Figure 1.**
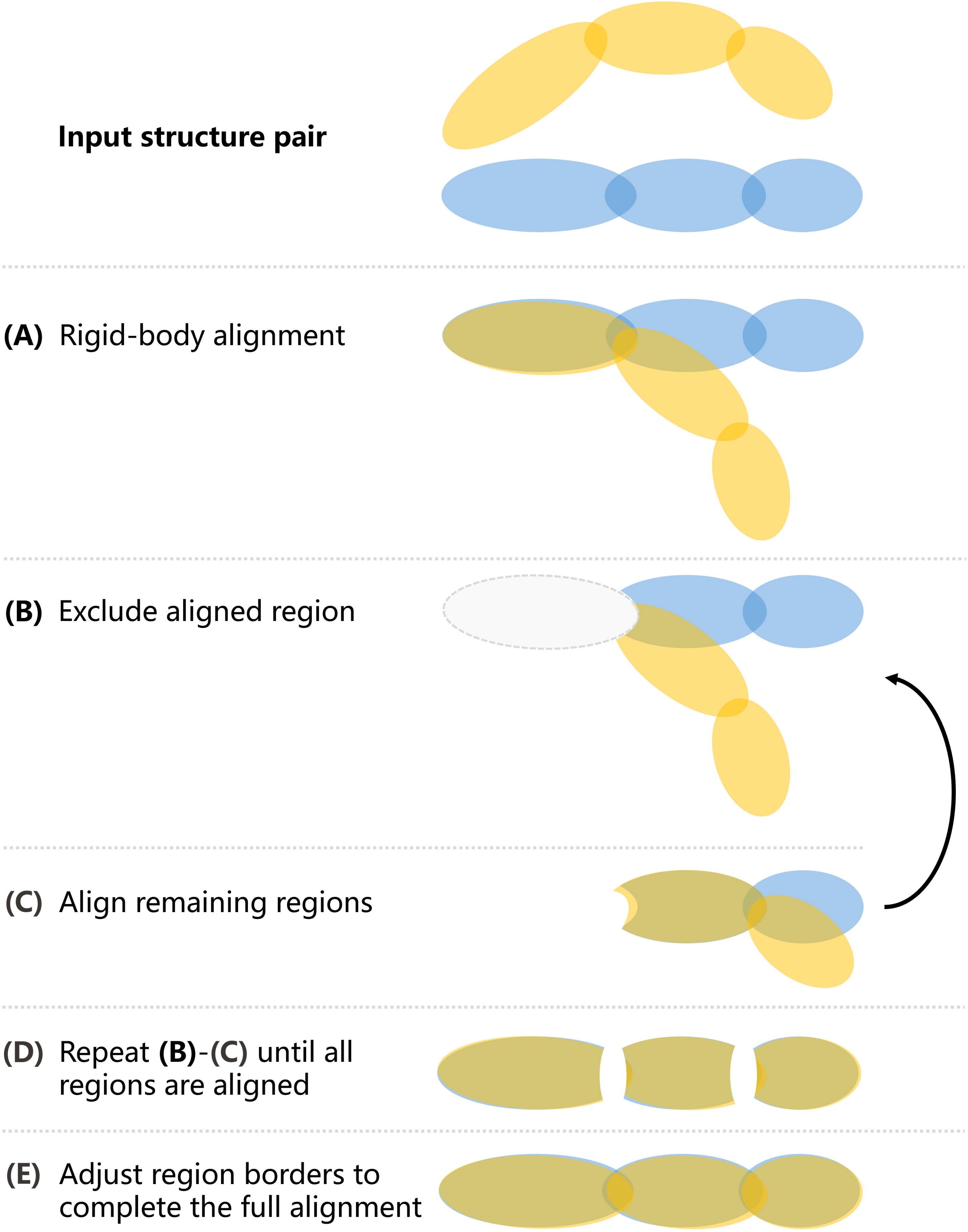
Workflow of incremental rigid-body alignment algorithm (US-Flexalign-IA). (A) Initial rigid-body alignment. (B) Exclusion of aligned regions. (C) Alignment of remaining regions. (D) Iterative hinge identification. (E) Boundary smoothing and alignment re-assignment.

1. Initial rigid-body alignment (**Figure 1A**). A rigid-body global alignment is performed using the TM-align algorithm (15,16) to establish the baseline alignment and obtain the primary rigid-body transformation matrix (*U*_0_,*t*_0_), where the 3×3 matrix *U*_0_ is the rotation matrix while *t*_0_ is the translation vector (**Supplementary Figure S1**).
2. Exclusion of aligned regions (**Figure 1B**). Residues successfully aligned within the distance threshold *d*_0_ in the preceding iteration are excluded from subsequent sub-region alignment steps.
3. Alignment of remaining regions (**Figure 1C**). The unaligned structural regions are extracted and re-aligned using the TM-align algorithm.
4. Iterative hinge identification (**Figure 1D**). Steps 2 and 3 are repeated recursively to search for up to *H*_max_ transformation matrices (specified by the “-hinge” option of the program, default = 9). A newly identified rigid-body transformation is appended to the transformation set τ= {( *U*_*k*_, *t*_*k*_)} only if it aligns at least five additional residues.
5. Boundary smoothing and alignment re-assignment (**Figure 1E**). Upon completion of hinge identification, each aligned residue pair is reassigned to the transformation matrix *k* (where *k* ∈ [0, *H*_max_]) that minimizes its inter-residue distance:

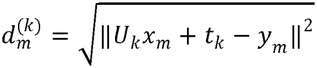

where *x*_*m*_ and *y*_*m*_ denote the 3D coordinate vectors of the equivalent residues in the *m*-th aligned pair from the first and second structures, respectively. Subsequently, to eliminate unphysical fragmentation, spatial smoothing rules are applied to reassign short, discontinuous alignments to their adjacent dominant structural blocks.

During these iterative processes, we used two variants of the TM-align algorithm for rigid-body alignment: the full version that uses all five initial alignments (**Supplementary Figure S1A**), and another stripped-down version that ignores secondary structure assignment when initializing the alignments (**Supplementary Figure S1B**). This results in two sets of final flexible alignments, from which the alignment with the higher global TM-score is retained. Furthermore, if no more than one hinge is identified and the aligned length covers less than 60% of the smaller structure (min (*L*_*x*_, *L*_*y*_)), a fallback refinement pass is executed (**Supplementary Figure S2**), which cross-aligns the matched regions of one structure against the unmatched regions of the other to recover severely displaced domains.

### AFP-guided Block Realignment Algorithm

To further refine flexible alignment results, US-Flexalign incorporates an enhanced strategy based on AFP optimization (US-Flexalign-AFP), which is its default mode. It was inspired by the flexible fragment-chaining paradigm of FATCAT but is far more computationally efficient than the latter (See **Supplementary Table S1** for point-by-point comparisons of implementation details between the two algorithms).

US-Flexalign-AFP first uses US-Flexalign-IA described above as a baseline assessment. If the resulting TM-score reaches TM_pass_ (default = 0.85), the result of US-Flexalign-IA is retained without further executing US-Flexalign-AFP. Otherwise, it executes the following AFP-based alignment (**Figure 2**):

**Figure 2.**
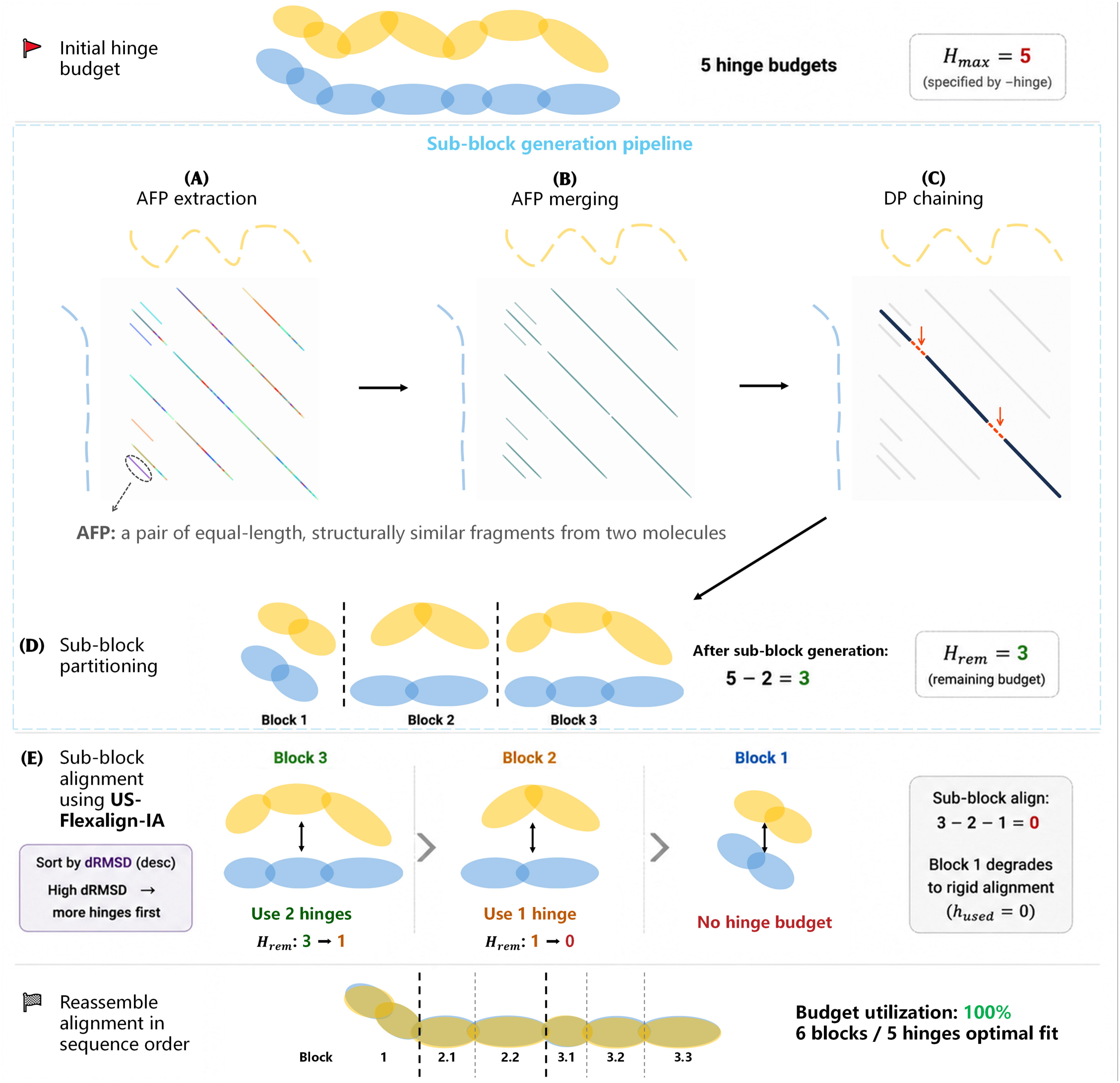
Key steps of the AFP-guided block realignment algorithm (US-Flexalign-AFP). A representative workflow example configured with a maximum budget of five hinges (*H*_max_ =5, specified by “-hinge”) is illustrated. The initial US-Flexalign-IA baseline assessment and final selection from dual parameter sets are omitted for visual clarity. (A) AFP extraction. Candidate aligned fragment pairs (AFPs; fixed length = 12 residues) between the two structures are visualized in a 2D alignment dot plot, where each distinct colored diagonal segment denotes an individual AFP characterized by high structural similarity and low coordinate RMSD. (B) AFP merging. Collinear AFPs situated along the same matrix diagonal are concatenated into extended rigid fragments to reduce the downstream dynamic programming search space. (C) DP chaining. A dynamic programming algorithm connects a subset of merged AFPs into an optimal global path, penalizing large spatial transitions as localized hinges (*indicated by red dashed breaks and arrows*). (D) Sub-block partitioning. The macromolecule is partitioned into initial rigid sub-blocks separated by the DP-identified boundary hinges. Dividing the structure into three initial blocks inherently consumes two boundary hinges, leaving a remaining budget of *H*_rem_ = 5 − 2 = 3. (E) Sub-block alignment using US-Flexalign-IA. Sub-blocks are prioritized in descending order of intra-molecular deformation (dRMSD) to dynamically allocate the remaining hinge budget. Incremental rigid-body alignment is applied sequentially: *Block 3* consumes two hinges (*H*_rem_: 3 → 1), *Block 2* consumes one hinge (*H*_rem_: 1 → 0), and *Block 1* degrades to rigid-body alignment once the budget is exhausted. Bottom panel: Alignment reassembly. All aligned sub-blocks are reassembled in sequence order (*Blocks 1, 2*.*1, 2*.*2, 3*.*1, 3*.*2, and 3*.*3*), yielding six rigid blocks with all five available hinges utilized (100% budget utilization). Mathematical formulations and technical details of the sub-block generation pipeline (Steps 1–4, corresponding to Panels A–D) are provided in *Supplementary Text S1*.

1. AFP definition and extraction (**Figure 2A**). The algorithm builds the flexible alignment by chaining AFPs, which are continuous, fixed-length (=12 residues) local structural matches between the two structures. Furthermore, an upper-bound pruning strategy is applied: candidate fragment pairs are ignored if the theoretical maximum alignment length passing through them cannot yield a TM-score higher than the TM-score achieved by US-Flexalign-IA (**Supplementary Text S1**). For the surviving candidates, the Kabsch algorithm is utilized to calculate their RMSDs, retaining only those below a specific distance threshold RMSD_cut_.
2. Collinear AFP merging (**Figure 2B**). To reduce the downstream search space, the algorithm consolidates collinear AFPs—fragments located on the same matrix diagonal, i.e., sharing the identical sequence index offset. When adjacent AFPs overlap or seamlessly extend one another, their coordinate segments are concatenated. The Kabsch algorithm is dynamically re-applied to this extended fragment to evaluate its overall RMSD. If the re-calculated RMSD satisfies the distance threshold RMSD_cut_, the smaller AFPs are permanently merged into a longer rigid block, and their lengths and alignment scores are updated accordingly.
3. Dynamic programming (**Figure 2C**). Following extraction and merging, a dynamic programming (DP) algorithm connects a subset of these scattered AFPs into a single, globally consistent alignment path (see **Supplementary Text S1** for details). The objective is to maximize structural similarity while penalizing unnatural breaks. Crucially, because AFP merging may introduce sequence overlaps and irregular residue spacings, a tailored gap penalty function is formulated to effectively prevent chaining conflicts. Additionally, transitions requiring substantial spatial rotations or translations are penalized as topological twists, with the maximum permitted hinges controlled by the user-configurable “-hinge” option.
4. Dual-parameter sub-block partitioning **(Figure 2D)**. Once the optimal DP path is traced, the sequence is partitioned into rigid sub-blocks separated by the identified hinges. To avoid arbitrary boundary assignments, this pipeline uses two sets of RMSD cutoffs: one with lenient RMSD_cut_ = 3 Å and the other with strict RMSD_cut_ = 2 Å (see **Supplementary Table S1** and **Supplementary Text S1** for details). For each set, candidate blocks are dynamically split or merged based on localized structural deviations, *i*.*e*., internal distance variations between consecutive AFPs. This ensures the exploration of both coarse-grained and fine-grained domain segmentations.
5. Greedy hinge budgeting and sub-block realignment **(Figure 2E)**. When a maximum hinge limit (*H*_max_) is specified via the “-hinge” option, partitioning the structure into *N* initial sub-blocks across the preceding steps inherently consumes *N* − 1 boundary hinges. The remaining hinge budget, defined as *H*_rem_ = max(0, *H*_max_ − *N* + 1), is then dynamically allocated to accommodate further intra-block conformational flexibility. Specifically, sub-blocks are prioritized in descending order of their dRMSD (**Supplementary Text S2**) to target regions with the highest internal deformation. The incremental rigid-body alignment algorithm is applied to each sub-block sequentially, setting its allowable hinge count to the entire currently available *H*_rem_. The hinges actually consumed by a sub-block are dynamically deducted from this pool. Once *H*_rem_ is exhausted, all subsequent sub-blocks are strictly restricted to rigid-body alignment.

Finally, the stitched multi-body alignments derived from both RMSD cutoff sets are evaluated, and the alignment achieving the highest global TM-score is selected as the final result.

## RESULTS

### Overall Performance on Protein Flexible Structure Alignment

We first evaluate the agreement between US-Flexalign alignments (as well as alignments from existing methods) and expert curated reference alignments. Here, expert-curated reference alignments are provided by the RIPC benchmark (17) for 23 structure pairs with repetitions, indels, permutations and conformational changes. The alignment accuracy (*A*_0_) was quantified as:

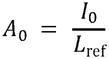

where *L*_ref_ denotes the length of the reference alignment curated by human experts, while *I*_0_ represents the number of aligned residue pairs coincide with the reference alignment. Evaluation on the RIPC dataset demonstrated superior alignment accuracy for US-Flexalign relative to existing structural alignment engines (**Figure 3A**), including two classical flexible alignment methods (FATCAT and Matt, **Supplementary Text S3**) as well as six rigid-body alignment tools: CE (18), DALI (19), MATRAS (20), Cα-match (21), SHEBA (22) and US-align. Both US-Flexalign modes—US-Flexalign-IA (with “-noafp” option) and US-Flexalign-AFP—achieved a median *A*_0_ of above 0.83, substantially outperforming the most accurate baseline method (Matt) by 25% higher *A*_0_. Importantly, rigid-body US-align yielded a median *A*_0_ of only 0.50 (similar to conventional rigid methods like DALI and CE), indicating that the accuracy improvement of US-Flexalign is driven mainly by its advanced flexible alignment engine rather than the TM-score objective function alone. Although the small sample size precluded statistical significance (17), a consistent superiority in alignment quality was evident. This pronounced accuracy gain underscores the ability of US-Flexalign to faithfully recover reference residue-level correspondences in challenging structural relationships.

**Figure 3.**
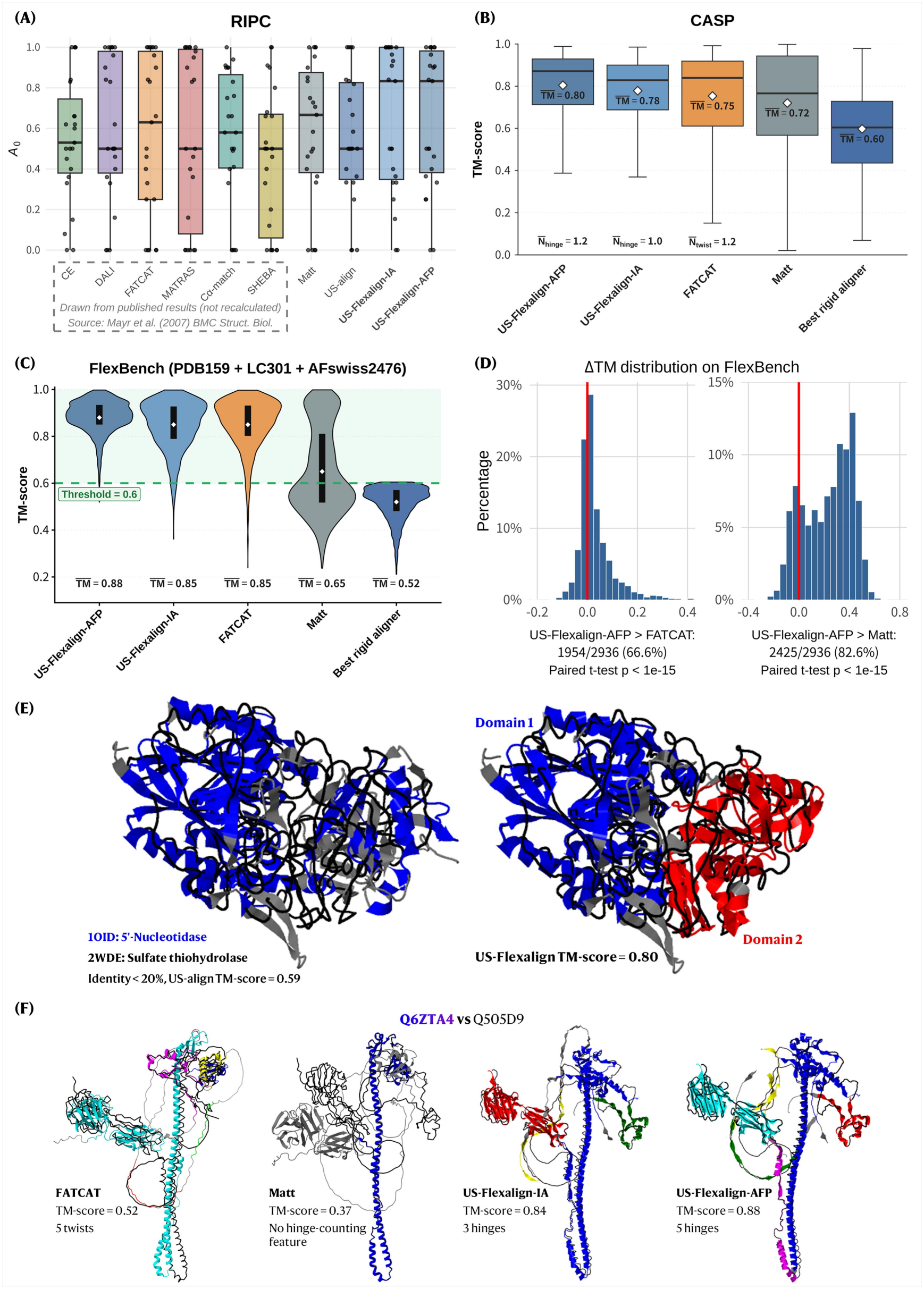
Performance of US-Flexalign on protein flexible structure alignment. Box plots comparing alignment accuracy (*A*_0_) on the RIPC dataset across US-Flexalign-IA, US-Flexalign-AFP and other structure alignment tools. Black horizontal lines inside boxes denote median values. Since benchmark results for FATCAT as well as five rigid aligners on the RIPC dataset were already available but some of the aligners are no longer available as standalone programs, the benchmark results of the RIPC paper (Mayr et al., 2007) were directly adopted without recalculation. (B) Box plots comparing TM-score distributions across 12,280 target–prediction structure pairs derived from 30 multi-domain targets spanning CASP14–CASP16 for US-Flexalign-AFP, US-Flexalign-IA, FATCAT, Matt, and the best rigid aligner. The “best rigid aligner” represents the highest TM-score achieved among four representative rigid-body alignment tools: US-align, CE, DALI, and SHEBA (MATRAS and Cα-match were not evaluated here because their standalone programs are not available). White diamonds denote mean TM-scores 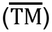, black horizontal lines within boxes indicate median values, and box boundaries mark the interquartile range. The average number of hinges utilized 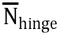 for US-Flexalign and 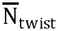 for FATCAT) is annotated beneath each method. (C) Violin plots displaying TM-score distributions for US-Flexalign-AFP, US-Flexalign-IA, FATCAT, Matt and the best rigid aligner on the FlexBench collection (2,936 pairs, encompassing PDB159, LC301, and AFswiss2476). White diamonds represent mean values, and thick vertical black bars indicate interquartile ranges. Green horizontal dashed lines mark the universal flexible alignment TM-score threshold of 0.6. Annotated text at the bottom denotes the mean TM-score. (D) Histograms showing the distribution of TM-score differences (ΔTM) between US-Flexalign-AFP and FATCAT (left) and between US-Flexalign-AFP and Matt (right) across all pairs in FlexBench. Red vertical lines indicate ΔTM=0. Annotations report the number and percentage of pairs where US-Flexalign-AFP outperforms the baseline, along with one-tailed paired t-test *p*-values. (E) Representative case from the PDB159 benchmark illustrating remote homology detection between 5’-nucleotidase (PDB ID: 1OID, colorful cartoon) and sulfate thiohydrolase SoxB (PDB ID: 2WDE, black trace), which share less than 20% sequence identity. The rigid-body alignment (left) yields a TM-score of 0.59, whereas the flexible alignment (right) reveals the conserved two-domain architecture and improves the TM-score to 0.80. (F) Flexible structural alignments of AlphaFold-predicted human TRIM67 (Q6ZTA4, colorful cartoon) and mouse Trim67 (Q505D9, black trace). From left to right, the panels show structural alignment generated by FATCAT (TM-score = 0.52, 5 twists), Matt (TM-score = 0.37), US-Flexalign-IA (TM-score = 0.84, 3 hinges), and US-Flexalign-AFP (TM-score = 0.88, 5 hinges). In the cartoon representation, unaligned regions are shown in gray, while Domains 1, 2, 3, 4, 5 and 6, as determined by hinge locations, are colored in blue, red, green, yellow, magenta and cyan, respectively.

We further benchmarked US-Flexalign on multi-domain targets from the Critical Assessment of Structure Prediction (CASP) challenges. In multi-domain protein modeling, computational methods frequently generate accurate folds for individual compact domains but struggle to capture their correct relative orientations. Aligning experimentally resolved native structures against such predicted models provides an objective testbed to examine whether a flexible aligner can reconcile domain reorientations. We selected 30 multi-domain targets (spanning CASP14–CASP16, each containing 2 to 4 domains; **Supplementary Table S2**) paired with their predictions (12,280 pairs in total). To ensure a fair comparison and avoid over-fitting by excessive fragmentation, the maximum allowable hinge count for US-Flexalign and the twist limit for FATCAT were strictly capped at N_domain_ − 1. Under this constrained setup, US-Flexalign and FATCAT consumed nearly identical average numbers of hinges 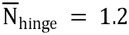 for US-Flexalign-AFP and 1.0 for US-Flexalign-IA, versus 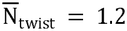 for FATCAT), while both US-Flexalign-AFP and US-Flexalign-IA achieved significantly higher alignment quality (mean TM-scores of 0.80 and 0.78, respectively) than FATCAT (mean TM-score = 0.75, paired *t*-test *p* ≪0.001). Meanwhile, Matt yielded a lower mean TM-score of 0.72 despite lacking explicit hinge constraints, and available rigid aligners yielded much lower TM-scores due to severe inter-domain swiveling (**Figure 3B**). These results indicate that US-Flexalign can accurately identify inter-domain displacements under tight hinge constraints.

Classical benchmarks such as RIPC offer valuable expert-curated ground truth, yet their modest dataset scale may fail to fully meet the expanding requirements of modern structural bioinformatics fuelled by the rapid accumulation of structure predictions and advanced AI-driven conformational sampling. To bridge this gap, we generated three large-scale datasets (see **Supplementary Text S4, Supplementary Figure S3-S4** for construction details), which are collectively referred to as the FlexBench collection, to encompass three key contemporary scenarios: structural analogues detectable only by flexible alignment (PDB159), simulated conformational transitions of long-chain proteins (LC301), and large-scale predicted structures for homologous protein pairs (AFswiss2476). Performance on the FlexBench collection further highlighted the robustness and efficacy of US-Flexalign (**Figure 3C–3D, Supplementary Table S3**). Across all FlexBench datasets, US-Flexalign-AFP achieved superior alignment quality, with its TM-score distributions significantly outperforming those of FATCAT and Matt (paired *t*-test *p* ≪0.001, **Figure 3D, Supplementary Figure S5**). US-Flexalign-IA yielded lower average scores than its AFP-enhanced counterpart, but it demonstrated high alignment reliability, ranking second only to US-Flexalign-AFP in terms of the count of false negatives (FNs; structure pairs with TM-score < 0.6) while avoiding the severe low-score outliers observed in alternative flexible alignment engines. It also exhibited the highest computational speed among all tested algorithms on the AFswiss2476 benchmark (**Supplementary Table S3**). Notably, when equipped with the “-fast” option, both US-Flexalign-AFP and US-Flexalign-IA ran 3-5 times faster than FATCAT (1.8 seconds and 1.2 seconds per pair, respectively, versus 7.6 seconds per pair on an Intel^®^ Xeon^®^ Gold 6149 CPU) without compromising TM-score distributions. The “-fast” option applies a heuristic acceleration algorithm inherited from the underlying TM-align engine. In rigid alignments, it typically yields substantial speedups with negligible accuracy loss (23), and this advantage seemingly carries over to flexible alignments.

As illustrated in **Supplementary Figure S6**, US-Flexalign maintained high coverage alongside tightly controlled RMSD values. It should be noted that regarding alignment coverage, FATCAT exhibited the highest overall coverage across all benchmark datasets. However, its corresponding RMSD distributions revealed substantial upper tails extending up to >20 Å, indicating that FATCAT tends to extend aligned regions aggressively to maximize coverage, which can lead to large global spatial deviations in certain cases (see **Supplementary Figure S6D** for an example from the LC301 dataset). Conversely, Matt displayed the opposite extreme: while maintaining exceptionally low RMSD values (<2 Å), it suffered from a drastic reduction in coverage, reflecting a conservative strategy that prioritizes strict local geometric accuracy over alignment completeness. Integrated with the TM-score evaluations in **Figure 3C**, these metrics demonstrate that the TM-score scoring framework enables US-Flexalign to establish balanced residue correspondences, effectively mitigating both over-alignment and under-alignment.

To illustrate the practical efficacy of US-Flexalign in remote homology detection, a representative pair from the PDB159 dataset was examined (**Figure 3E**): 5’-nucleotidase (PDB ID: 1OID) and sulfate thiohydrolase SoxB (PDB ID: 2WDE). This pair is a well-documented case of remote homology in the “twilight zone”. Both enzymes are hydrolases with conserved metallic ion binding residues. Their deep evolutionary kinship is conserved in their active-site architecture despite diverged catalytic functions and undetectable sequence similarity (24). Historically, characterizing such elusive structural relationships required expert structural analysis and manual domain deconstruction. In contrast, both US-Flexalign-IA and US-Flexalign-AFP successfully established a high-confidence structure alignment with a TM-score of 0.80 in a fully automated manner, effectively capturing their structural flexibility across their shared two-domain architecture. Although FATCAT achieves an equivalent TM-score of 0.80, US-Flexalign is ∼2.6-fold faster in this case, a throughput advantage that becomes critical when scaling to database-wide evolutionary prospecting.

Beyond experimentally determined crystal structures, the post-AlphaFold era introduces new challenges for structure alignment. AlphaFold models frequently contain extended low-confidence regions (e.g., pLDDT < 70), corresponding to intrinsically disordered regions or flexible linkers, which can introduce substantial uncertainty in inter-domain orientations. To evaluate the capability of US-Flexalign on such predicted models, we examined a representative orthologous pair from the AFswiss2476 benchmark (**Figure 3F**): human TRIM67 (UniProt: Q6ZTA4) and mouse Trim67 (UniProt: Q505D9). Despite their high sequence identity (over 90%), the two AlphaFold models exhibit pronounced inter-domain deviations across their multi-domain architectures. Existing methods showed limited ability to accommodate these large structural rearrangements. FATCAT introduced five twists but failed to correctly align the essential coiled-coil stalk, resulting in a low TM-score of 0.52. Conversely, Matt aligned primarily the central coiled-coil stalk while failing to match most of the remaining domains, yielding a TM-score of only 0.37. In contrast, US-Flexalign-IA required only three hinges to recover the global topology and achieved a substantially higher TM-score of 0.84. Furthermore, the enhanced US-Flexalign-AFP refined block alignments across the entire scaffold, elevating the TM-score to 0.88 with five hinges. These results demonstrate the ability of US-Flexalign to accommodate substantial conformational heterogeneity and flexible regions in predicted protein structures.

We note that the number of hinges in US-Flexalign equals the number of additional coordinate transformation matrices introduced. In certain cases, a localized structural change—such as a loop inversion between two rigidly co-oriented domains—can be represented by a single hinge, a feature inherently supported by US-Flexalign-IA (**Supplementary Figure S7A**). This formulation achieves non-contiguous rigid-body alignment using fewer transformation matrices. By comparison, US-Flexalign-AFP tends to introduce conventional sequence-boundary hinges (analogous to twists in FATCAT), though it can still incorporate such “bridging hinges” during the final sub-block realignment step. The design of US-Flexalign-AFP also enables it to introduce more hinges under the same hinge budget to refine alignment quality (**Supplementary Figure S7B**). Given that the scale and complexity of current structural data far exceed those available when early flexible alignment algorithms were developed, aligning complex structures often requires a larger number of hinges to achieve satisfactory results (**Supplementary Figure S7C**). These characteristics of US-Flexalign therefore enhance its ability to handle complex alignment tasks.

### Overall Performance on RNA Flexible Structure Alignment

Owing to intrinsic conformational flexibility, experimentally determined RNA structures from X-ray crystallography or cryo-EM frequently contain unresolved loops, flexible terminal extensions, or internal segments that are absent from the deposited models. A representative example is provided in **Supplementary Figure S8A**. To evaluate the robustness of US-Flexalign in handling such structural discontinuities, we selected RNA structure pairs containing unresolved regions from the positive subset of the RNA benchmark dataset (**Supplementary Figure S3**) and compared its performance with RNAhugs. RNAhugs successfully processed only 172 of these structure pairs within its default 5-min time limit. As illustrated in **Figure 4A**, US-Flexalign-IA achieved a higher TM-score than RNAhugs on all pairs. This dominance is consistently mirrored by the RMSD and coverage distributions: US-Flexalign-IA simultaneously achieved lower RMSD (despite RNAhugs enforcing a default RMSD cutoff of 3.5 Å) and higher alignment coverage across the RNA benchmark dataset. These results highlight the robustness of US-Flexalign in aligning experimentally determined RNA structures containing unresolved regions and its potential for automated topology discovery across diverse PDB models.

**Figure 4.**
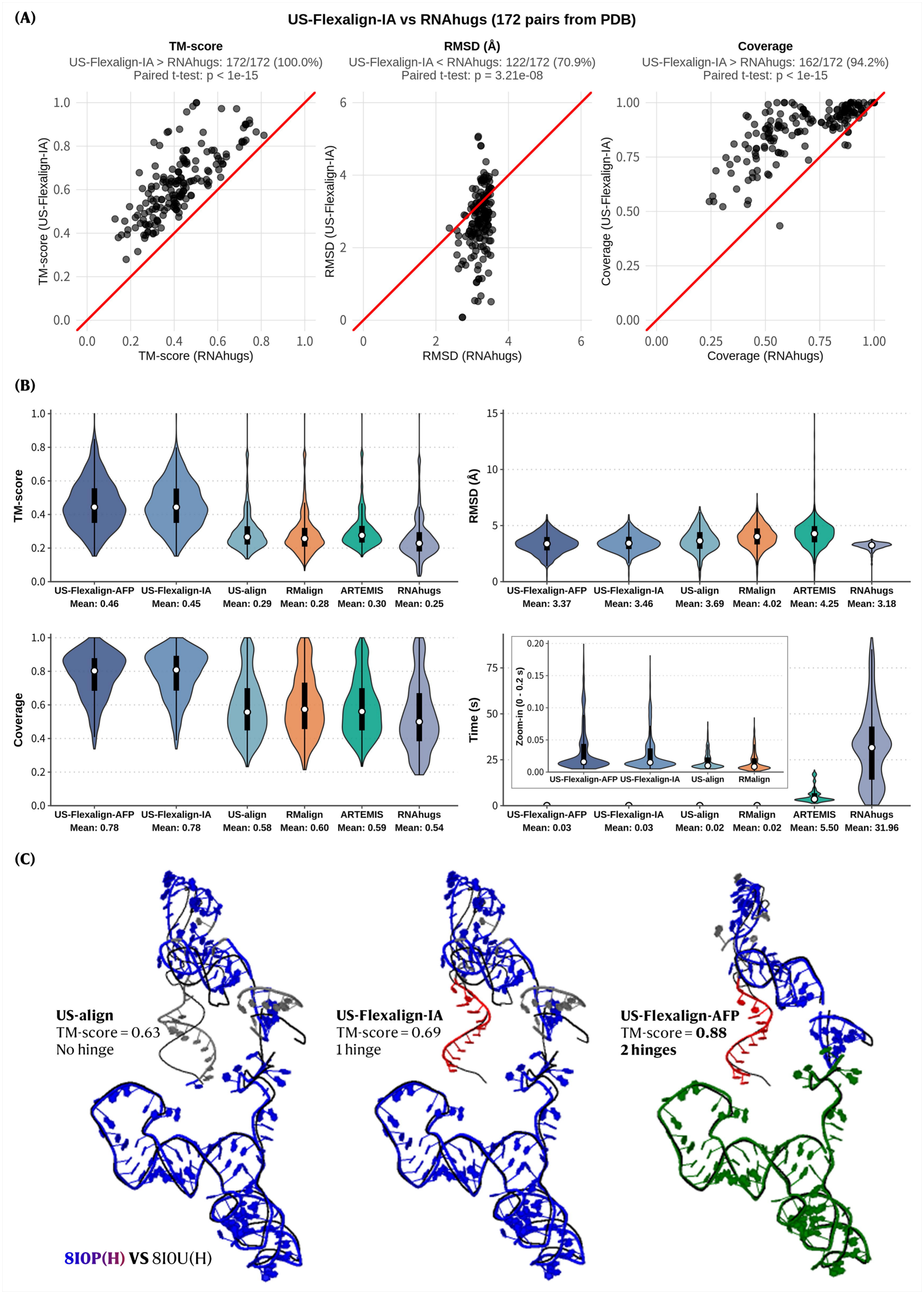
Performance of US-Flexalign on RNA flexible structure alignment. (A) Pairwise comparison of TM-score, RMSD, and alignment coverage between US-Flexalign-IA and RNAhugs across 172 positive RNA structure pairs. Red diagonal lines denote equal performance (*y* = *x*). One-tailed paired *t*-test *p*-values and win percentages are annotated above each panel. (B) Benchmark evaluation of RNA structure alignment tools on the RNA-Puzzles dataset. Violin plots illustrate the performance distributions across four key alignment metrics: TM-score (top-left), RMSD (Å, top-right), alignment coverage (bottom-left), and computational runtime in seconds (bottom-right) for US-Flexalign-AFP, US-Flexalign-IA, US-align, RMalign, ARTEMIS, and RNAhugs evaluated on common native–decoy pairs. In each panel, the violin contours represent the kernel density distribution, internal black boxes denote the interquartile range (IQR, 25th–75th percentiles), and central white circles indicate median values. The mean value for each method is annotated directly beneath its respective x-axis label. In the runtime panel (bottom-right), an inset plot zooms in on the 0–0.20 s interval to resolve distribution details among the sub-second methods (US-Flexalign-AFP, US-Flexalign-IA, US-align, and RMalign). (C) Structure alignment of RNA chains 8I0P:H and 8I0U:H using different alignment strategies: US-align (left, no hinge, TM-score = 0.63), US-Flexalign-IA (middle, 1 hinge, TM-score = 0.69), and US-Flexalign-AFP (right, 2 hinges, TM-score = 0.88). Distinct aligned blocks of the 8I0P scaffold are rendered in distinct colors (unaligned regions in gray), while the 8I0U target is rendered as a thin black backbone trace to clearly distinguish hinge-separated sub-blocks.

To further assess the ability of US-Flexalign to recover structural correspondences under substantial conformational deviations, we performed an additional benchmark on the RNA-Puzzles (25) standardized dataset (v1.3, 1,061 pairs with chain A selected). We compare US-Flexalign-AFP (with “-hinge 9”) and US-Flexalign-IA with RNAhugs, US-align, RMalign, and ARTEMIS. Originally established as a community-wide blind assessment of RNA tertiary structure prediction, the RNA-Puzzles repository contains experimentally determined reference structures together with diverse computational models ranging from near-native conformations to highly distorted states. This naturally paired setup makes the dataset a stringent testbed for evaluating whether an alignment method can recover broad structural correspondences in the presence of large prediction-induced deformations, rather than collapsing onto an isolated rigid core. As shown in **Figure 4B**, US-Flexalign-AFP and US-Flexalign-IA achieved the top two mean TM-scores (0.46 and 0.45, respectively) while attaining the highest alignment coverage (0.78). Although RNAhugs yielded a slightly lower mean RMSD (3.18 Å versus 3.37-3.46 Å), this improvement was accompanied by severely restricted alignment extent (mean coverage of only 0.54). In contrast, US-Flexalign maintained comparable coordinate-level accuracy while capturing a substantially larger proportion of the global structure. This advantage does not stem from excessive hinge introduction. Indeed, even when restricted to a single hinge, US-Flexalign-IA significantly outperformed ARTEMIS (the runner-up baseline in TM-score) across all three metrics on over 80% of targets (paired *t*-test *p* ≪0.001, **Supplementary Figure S9**). Moreover, both US-Flexalign-AFP and US-Flexalign-IA accomplished these flexible alignments with mean runtimes of only 0.03 s—operating approximately 1,000-fold faster than RNAhugs (31.96 s), while remaining comparable in speed to rigid-body methods such as US-align (0.02 s) and RMalign (0.02 s).

Although originally developed for protein alignment, US-Flexalign-AFP could be directly extended to RNA macromolecules with little re-parameterization. As illustrated in **Figure 4C**, US-Flexalign-AFP accepts RNA structure inputs without any pre-processing. In the alignment of chain H from PDB ID: 8I0P and chain H from PDB ID: 8I0U (both representing U2 snRNA from different complexes), rigid alignment yields a baseline TM-score of 0.63, and US-Flexalign-IA achieves 0.69 with a single hinge. Remarkably, US-Flexalign-AFP successfully captures two hinges, elevating TM-score to an outstanding 0.88. Although such performance advantage across the overall RNA benchmark is less pronounced than on proteins—largely due to the smaller scale and lower structural diversity of current RNA databases—US-Flexalign-AFP demonstrates potential for resolving complex RNA structure alignments.

In addition, the generalized alignment framework of US-Flexalign readily applies to DNA structures as well (**Supplementary Figure S8B**). Although conformational divergence plays a less critical functional role in DNA than in RNAs or proteins, this extension underscores the versatility and transferability of US-Flexalign across diverse biopolymers.

### Ablation Study for AFP-guided Block Realignment Algorithm

Given its multi-stage design, a dedicated component-wise ablation study was established to rigorously verify that the workflow refinements and parameter optimizations integrated into US-Flexalign-AFP yield demonstrable performance gains. Distinct execution configurations were constructed and evaluated across the complete FlexBench dataset (2,936 pairs) using “USFlexalign -afp -hinge 5” as the standardized baseline command:

- Initialization: Omitting the incremental rigid-body alignment baseline.
- Fragment Geometry Scaling: Modifying the default AFP length to 16 and 8, the latter of which was used by FATCAT.
- Assembly: Disabling the intermediate AFP merging routine.
- Filtering: Removing the strict parameter set.
- Convergence and Speed Optimization: Elevating the baseline TMpass threshold to 1.00 (“-TMpass 1.00”), as well as combining this elevated threshold with the acceleration flag (“-TMpass 1.00 -fast”).

Analysing fragment geometry scaling revealed that the AFP length of 12 set by US-Flexalign-AFP yielded significantly higher TM-score distributions than length 8 used by FATCAT (*p* = 3.26 ×10^−5^, paired *t*-test) and length 16 (*p* = 4.26 ×10^−9^), while exhibiting intermediate computational speed (**Figure 5**). This confirms that an AFP length of 12 establishes an optimal trade-off between local structural granularity and alignment continuity.

**Figure 5.**
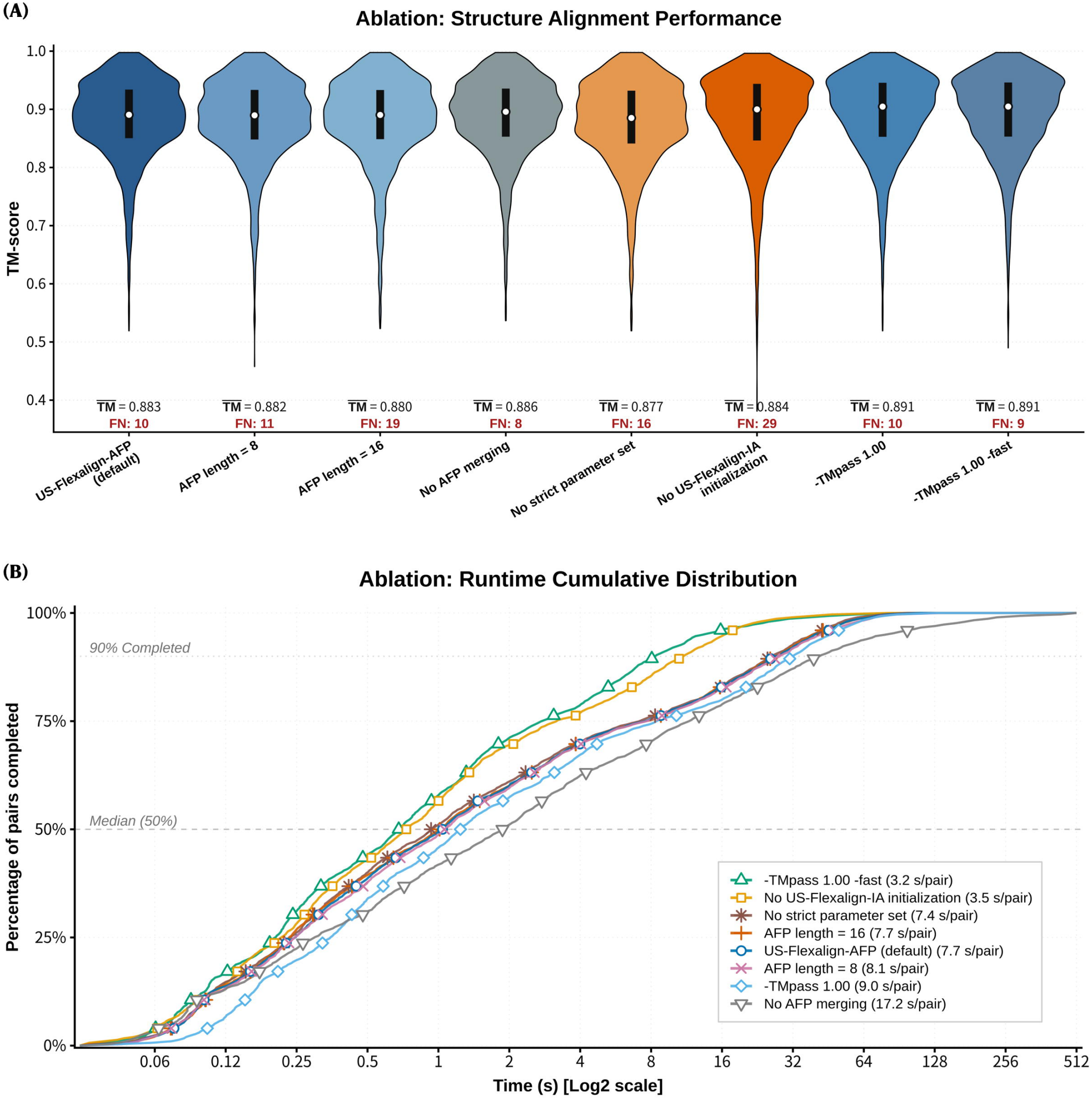
Component-wise ablation study of US-Flexalign-AFP on the FlexBench dataset. (A) Violin plots displaying TM-score distributions across eight execution configurations evaluated on all 2,936 structure pairs in the FlexBench dataset. White circles represent median values, and thick vertical black bars indicate the interquartile range. Annotated text at the bottom denotes mean TM-score and the number of false negatives (FNs; structure pairs failing to reach the universal threshold with TM-score < 0.6). (B) Cumulative runtime distribution curves showing the percentage of completed structure pair alignments as a function of execution time per pair (in seconds, log_2_ scale). Dotted horizontal lines mark the 50% (median) and 90% completion milestones across the tested configurations.

Disabling collinear AFP merging (“No AFP merging” in **Figure 5**) reduced FNs to 8, but imposed severe computational overhead, making it the slowest configuration tested. Conversely, omitting the strict parameter set (“No strict parameter set”) during dual-parameter block realignment produced a minor reduction in execution time but caused a profound drop in alignment accuracy (*p* = 1.04 × 10^−63^), increasing the number of FNs (TM-score < 0.6) from 10 to 16. Together, these results demonstrate that the workflow refinements introduced in US-Flexalign-AFP—diagonal AFP merging for acceleration and incorporating a strict parameter set to capture subtle conformational shifts— should be considered justified.

Bypassing the initial incremental rigid-body alignment pass (“No US-Flexalign-IA initialization”) appeared beneficial based on its higher median TM-score and faster execution (**Figure 5**). However, on challenging targets, omitting initialization severely compromised alignment sensitivity, resulting in the highest false-negative rate among all tested modes (FN = 29, **Figure 5A**). Crucially, manually elevating the baseline threshold (“-TMpass 1.00”) achieved an equivalent TM-score boost while maintaining the low false-negative rate (FN = 10). This comparison strongly suggests that the apparent high-score advantage of omitting US-Flexalign-IA initialization most likely stems from easily aligned structure pairs that already satisfy the default baseline threshold (0.85). Furthermore, pairing this elevated threshold with the native acceleration flag (“-TMpass 1.00 -fast”) dramatically boosted computational throughput—reaching 90% completion faster than all other configurations (**Figure 5B**)—with no significant sacrifice in alignment accuracy ( *p*>0.05, **Supplementary Table S4**). Thus, US-Flexalign-IA initialization serves as a critical safeguard that suppresses false negatives on difficult targets, whereas simultaneously elevating the “-TMpass” threshold and enabling the “-fast” flag represents a safer strategy to accelerate computations.

## DISCUSSION AND CONCLUSION

We developed US-Flexalign, the first universal platform for flexible structure alignment of protein and RNA macromolecules under a unified TM-score scoring scheme. By integrating an incremental rigid-body alignment algorithm with an optimized AFP-guided block realignment engine, US-Flexalign accurately identifies residue-level correspondences across large-scale conformational transitions. Benchmark evaluations on comprehensive protein and RNA datasets demonstrate that US-Flexalign consistently outperforms state-of-the-art tools in alignment accuracy and computational efficiency. Furthermore, systematic ablation experiments confirmed that these key algorithmic refinements are essential for preserving alignment sensitivity while improving computational performance. In the era of rapidly expanding AI-predicted structures and simulated conformational ensembles, US-Flexalign provides a scalable and robust framework for investigating structural polymorphism, remote homology, and conformational dynamics across diverse biomolecules.

Notably, the significance of US-Flexalign to RNA structural bioinformatics may ultimately surpass its impact on proteins. In the near future, the structural data explosion is expected to expand from proteins to encompass broader classes of biomolecules, a transition for which the current RNA software ecosystem remains largely ill-prepared. In this context, US-Flexalign is, to our knowledge, the first standalone program capable of explicitly generating multiple spatial transformation matrices to perform flexible RNA structure alignment. By providing an open and extensible platform, we aim to facilitate broader community efforts toward establishing systematic analytical criteria, refining computational methodologies, and fuelling the continued development of RNA structural bioinformatics.

Despite its strengths, a notable limitation of US-Flexalign is its current inability to align oligomers. Many functional biomolecular machines operate as multi-subunit complexes, in which conformational changes can involve coordinated movements of individual subunits. Extending the current flexible alignment framework from individual chains to multi-chain complexes, particularly RNA-protein complexes, therefore represents an important direction for future development.

## CODE AVAILABILITY

US-Flexalign is available as an open-source C++ program at https://github.com/huiwenke/USFlexalign.

## DATA AVAILABILITY

Benchmark datasets have been deposited with the Figshare under https://doi.org/10.6084/m9.figshare.33327381.

## ACKNOWLEDGEMENT

We thank Dr. Chengda Tong from Southeast University and the National Industrial Innovation Center for Bio-manufacturing for the technical supports. We thank Dr. Xiaoqiong Wei for insightful discussions. We thank Dr. Jianyi Yang for providing the original C++ implementation of the TM-align algorithm, a variant of which is incorporated in US-Flexalign.

## FUNDING

This work was supported in part by the National Key Research and Development Program of China (2025YFA0923600 to CZ), the Strategic Priority Research Program of the Chinese Academy of Sciences (XDB1410000 to CZ), Guangdong talents program (2023ZT10Y032 to CZ), Shenzhen Science and Technology Program (KQTD20240729102054070 to CZ), the Ministry of Education, Singapore (MOE-T1251RES2309, MOE-T2EP20125-0014, and MOE-T2EP20225-0028 to YZ), the Agency for Science, Technology and Research (A*STAR), Singapore (IAF-PP H25J6a0034 to YZ), the National Research Foundation, Singapore (NRF-CRP33-2025-0003 and AI4SCT_2025-0014 to YZ), and the Cross Faculty Grant from the National University of Singapore (NUS) (CFG25-018 to YZ).

## CONFLICT OF INTEREST

None declared.

## Notes

https://doi.org/10.6084/m9.figshare.33327381

### Competing Interest Statement

The authors have declared no competing interest.

