## Supplementary for "US-Flexalign: a unified platform for flexible structure alignment of proteins and RNAs"

**Supplementary Information**

**Table of Contents**

**Supplementary Texts**

**Text S1.** Mathematical formulations and technical details of the sub-block generation pipeline in US-Flexalign-AFP.

**Text S2.** Mathematical Definition of Structural Similarity Metrics.

**Text S3.** Technical details on alignment evaluation of third-party tools.

**Text S4.** Construction of the FlexBench collection.

**Supplementary Figures**

**Figure S1.** Flowchart for the TM-align algorithm for rigid-body pairwise alignments implemented in US-Flexalign.

**Figure S2.** Illustration of the fallback refinement mechanism.

**Figure S3.** Determination of TM-score thresholds to distinguish related versus non-related structure pairs in flexible structure alignment.

**Figure S4.** TM-score distributions of rigid structure alignment tools on the FlexBench collection.

**Figure S5.** Pairwise TM-score comparisons between US-Flexalign-AFP and baseline methods across the FlexBench collection.

**Figure S6.** Evaluation of flexible structure alignment methods via coverage and RMSD distributions, alongside a representative case study.

**Figure S7.** Hinge characteristics of US-Flexalign.

**Figure S8.** Examples of US-Flexalign alignments of nucleic acid structures.

**Figure S9.** Supplementary evaluations on RNA flexible structure alignment.

**Supplementary Tables**

**Table S1.** Point-by-point comparison of implementation details between the original FATCAT and US-Flexalign-AFP.

**Table S2.** Summary of 30 multi-domain protein targets selected from CASP14, CASP15, and CASP16.

**Table S3.** Performance evaluation of protein flexible structure alignment methods across the FlexBench collection.

**Table S4.** Statistical significance testing (p-values) of “-TMpass 1.00” versus other ablation configurations.

**References**

**Text S1. Mathematical formulations and technical details of the sub-block generation pipeline in US-Flexalign-AFP.** To explore both coarse-grained and fine-grained domain segmentations, the sub-block generation pipeline (Steps 1–4 of US-Flexalign-AFP) is executed independently under two sets of geometric constraints: a lenient parameter set and a strict parameter set, which govern $\mathrm{RMS}D_{\mathrm{cut}}$, $\mathrm{RMS}D_{\mathrm{bad}}$, and $\mathrm{RMS}D_{\mathrm{local}}$. Exact numerical values for both sets are summarized in **Supplementary Table S1**.

1. AFP Definition and Extraction

Let two macromolecular structures be represented by their backbone trace coordinates $X=\{x_{i}\in\mathbb{R}^{3}\mid1\leq i\leq L_{1}\}$ and $Y=\{y_{j}\in\mathbb{R}^{3}\mid1\leq j\leq L_{2}\}$, where *i* and *j* are the residue indexes of Structure 1 and Structure 2, respectively, which have $L_{1}$ and $L_{2}$ residues. A sliding window of length $L_{\mathrm{frag}}=12$ residues is systematically traversed across both chains with a sampling stride $\delta=s_{\mathrm{val}}+1$. Candidate fragment pairs $\left( i,j \right)$ are filtered prior to rigid-body fitting using two progressive criteria:

(1) *Upper-bound TM-score pruning:*

$$\min\left( i,j \right)+min\left( L_{1}-i-L_{\mathrm{frag}}+1,L_{2}-j-L_{\mathrm{frag}} \right)+L_{\mathrm{frag}}\geq\mathrm{TM}_{\mathrm{base}}\cdot min\left( L_{1},L_{2} \right)$$

- where $\mathrm{TM}_{\mathrm{base}}$ denotes the baseline TM-score obtained from US-Flexalign-IA.

(2) *Intra-fragment terminal distance constraint:*

$$\left| \parallel x_{i}-x_{i+L_{\mathrm{frag}}-1}\parallel-\parallel y_{j}-y_{j+L_{\mathrm{frag}}-1}\parallel\right|\leq2\cdot\mathrm{RMSD}_{\mathrm{cut}}$$

Candidate pairs passing both criteria undergo optimal Kabsch superposition. If the fitted coordinate root-mean-square deviation satisfies $\mathrm{RMSD}\left( i,j \right)<\mathrm{RMSD}_{\mathrm{cut}}$, an initial AFP $A_{k}=\left( i_{k},j_{k},L_{\mathrm{frag}} \right)$ is retained with an intrinsic quality score:

$$S\left( A_{k} \right)=s_{\mathrm{res}}\cdot L_{\mathrm{frag}}\cdot\left[ 1-\left( \frac{\mathrm{RMSD}\left( A_{k} \right)}{\mathrm{RMSD}_{\mathrm{bad}}} \right)^{2} \right]$$

where $s_{\mathrm{res}}=3.0$ is the residue score weight and $\mathrm{RMSD}_{\mathrm{bad}}$ is the tolerance ceiling.

2. Collinear AFP Merging

To eliminate redundant seeds and reduce the DP matrix dimensionality, all AFPs positioned along the identical diagonal $d=i-j+L_{2}$ are sorted by starting index $i$ and merged sequentially. When two adjacent AFPs $A_{k}$ and $A_{k+1}$ overlap ($i_{k+1}\leq i_{k}+l_{k}$), the extended fragment spanning length $l'=\left( i_{k+1}+l_{k+1} \right)-i_{k}$ is re-evaluated via the Kabsch algorithm. The merged fragment replaces its components if $\mathrm{RMSD}_{\mathrm{merged}}<\mathrm{RMSD}_{\mathrm{cut}}$.

3. Dynamic Programming

Let $\mathcal{A=\{}A_{1},A_{2},\ldots,A_{N}\}$ be the sorted set of $N$ merged AFPs ordered by $\left( i_{m},j_{m} \right)$. The objective is to compute an ordered chain of non-overlapping AFPs that maximizes cumulative geometric match score while constraining the total number of rigid-body reorientations (twists/hinges) within a budget $H_{\max}$.

3.1 Recurrence Relation and Constrained Predecessor Search

For each merged AFP $A_{m}=\left( i_{m},j_{m},l_{m} \right)$, where $l_{m}$ is its length ($l_{m}\geq L_{\mathrm{frag}}$), let $F\left( m \right)$ denote the optimal chaining score terminating at $A_{m}$, and $H\left( m \right)$ denote the accumulated twist count:

$$F\left( m \right)=S\left( A_{m} \right)+\max_{p\mathcal{\in P}\left( m \right)}\left\{ F\left( p \right)+G\left( p,m \right)+T\left( p,m \right) \right\}$$

$$\text{subject to }H\left( p \right)+\tau\left( p,m \right)\leq H_{\max}$$

where $\mathcal{P}\left( m \right)$ is the set of admissible predecessor AFPs, $G\left( p,m \right)$ is the gap/overlap penalty, $T\left( p,m \right)$ is the twist deformation penalty, and $\tau\left( p,m \right)\in\{0,1\}$ is an indicator variable denoting the induction of a hinge transition. To accelerate predecessor querying, candidate search intervals are restricted to:

$$a_{1}\leq i_{p}\leq a_{3}, b_{1}\leq j_{p}\leq b_{3}$$

where $a_{3}=i_{m}-L_{\mathrm{frag}}$, $a_{2}=max\left( 0,a_{3}-\Delta_{\mathrm{mis}} \right)$, $a_{1}=max\left( 0,i_{m}-\Delta_{\mathrm{gap}}^{\max} \right)$, and identical bounds apply to $j$ coordinates ($b_{1},b_{2},b_{3}$), with $\Delta_{\mathrm{mis}}=2L_{\mathrm{frag}}=24$ and $\Delta_{\mathrm{gap}}^{\max}=L_{\mathrm{frag}}+40=52$.

3.2 Gap Penalty and Conformational Twist Distortion

Relative spatial shifts between $A_{p}$ and $A_{m}$ are captured by $\Delta i=i_{m}-\left( i_{p}+l_{p} \right)$ and $\Delta j=j_{m}-\left( j_{p}+l_{p} \right)$. The gap penalty $G\left( p,m \right)$ penalizes loop insertions as well as sequence-space backtrack overlaps:

$$G\left( p,m \right)=max\left( w_{\mathrm{gap}}\cdot g_{\mathrm{mis}}+w_{\mathrm{gap}}\cdot max\left( 0,max\left( \Delta i,\Delta j \right) \right), P_{\max} \right)$$

where $w_{\mathrm{gap}}=-0.5$, $g_{\mathrm{mis}}=-min\left( \Delta i,\Delta j,0 \right)$, and $P_{\max}=-5.0\cdot L_{\mathrm{frag}}/8.0=-7.5$. To quantify conformational strain and detect rigid-body boundary transitions between $A_{p}$ and $A_{m}$, an intra-molecular distance variation metric $\sigma^{2}\left( p,m \right)$ is evaluated via precomputed distance lookup tables:

$$\sigma^{2}\left( p,m \right)=\frac{1}{L_{\mathrm{frag}}^{2}}\sum_{k=0}^{L_{\mathrm{frag}}-1} \sum_{l=0}^{L_{\mathrm{frag}}-1} \left[ D_{1}\left( i_{m}+k,i_{p}+l \right)-D_{2}\left( j_{m}+k,j_{p}+l \right) \right]^{2}$$

With $d_{\mathrm{var}}\left( p,m \right)=\sqrt{\sigma^{2}\left( p,m \right)}$, the twist deformation penalty $T\left( p,m \right)$ and hinge assignment $\tau\left( p,m \right)$ are governed by a continuous transition function:

$$T\left( p,m \right)=\left\{ \begin{matrix} P_{\mathrm{twist}}, & \text{if }\sigma^{2}\left( p,m \right)\geq d_{\mathrm{cut}}^{2} \\ P_{\mathrm{twist}}\cdot\sqrt{\frac{d_{\mathrm{var}}\left( p,m \right)-\left( d_{\mathrm{cut}}-d_{\mathrm{smooth}} \right)}{d_{\mathrm{smooth}}}}, & \text{else if }d_{\mathrm{var}}\left( p,m \right)>d_{\mathrm{cut}}-d_{\mathrm{smooth}} \\ 0, & \text{otherwise} \end{matrix} \right.$$

where $d_{\mathrm{cut}}=5.0 \text{Å}$, $d_{\mathrm{smooth}}=4.0 \text{Å}$, and $P_{\mathrm{twist}}=-L_{\mathrm{frag}}\cdot s_{\mathrm{res}}-1=-37.0$.

4. Sub-block partitioning

Backtracking from the optimal DP terminal node $m^{*}=arg\max_{m}F\left( m \right)$ yields the global optimal sequence of chained AFPs $\mathcal{C}^{*}=\{A_{\left( 1 \right)},A_{\left( 2 \right)},\ldots,A_{\left( M \right)}\}$. Initial rigid blocks $\mathcal{B=\{}B_{1},B_{2},\ldots,B_{K}\}$ are aggregated by grouping consecutive AFPs whose internal distance variation satisfies $d_{\mathrm{var}}\left( A_{\left( k-1 \right)},A_{\left( k \right)} \right)<d_{\mathrm{cut}}$.

4.1 Iterative Block Splitting and Merging

To ensure strict conformational homogeneity within each block, candidate blocks undergo iterative refinement:

(1) *Bisection of strained blocks:* The coordinate RMSD of each candidate block $B_{k}$ is computed across all encompassed residues via Kabsch alignment. If $\mathrm{RMSD}\left( B_{k} \right)\geq\mathrm{RMSD}_{\mathrm{local}}$, the block is bisected at the internal AFP junction exhibiting maximal strain:

$$j^{*}=arg\max_{j\in B_{k}}d_{\mathrm{var}}\left( A_{\left( j-1 \right)},A_{\left( j \right)} \right)$$

- Bisection continues iteratively until all blocks satisfy the threshold or the maximum allowed block count ($H_{\max}+1$) is exhausted.

(2) *Pruning and consolidation:* Isolated blocks spanning fewer than $2L_{\mathrm{frag}}$ residues are pruned. Adjacent blocks $B_{k}$ and $B_{k+1}$ that pass coordinate superposition checks ($\mathrm{RMSD}\left( B_{k}\cup B_{k+1} \right)<\mathrm{RMSD}_{\mathrm{local}}$) are subsequently consolidated into unified rigid sub-blocks.

4.2 Block Boundary Calculation

For each consolidated sub-block $B_{k}$, let $\left[ s_{k}^{\left( 1 \right)},e_{k}^{\left( 1 \right)} \right]$ and $\left[ s_{k}^{\left( 2 \right)},e_{k}^{\left( 2 \right)} \right]$ represent the extreme residue bounds along Structure 1 and Structure 2. Block boundary cut-points separating adjacent rigid units are placed at the exact sequence midpoints of the inter-block linkers:

$$b_{k}^{\left( 1 \right)}=\left\lfloor\frac{e_{k}^{\left( 1 \right)}+s_{k+1}^{\left( 1 \right)}}{2} \right\rfloor, b_{k}^{\left( 2 \right)}=\left\lfloor\frac{e_{k}^{\left( 2 \right)}+s_{k+1}^{\left( 2 \right)}}{2} \right\rfloor, \forall k\in\{1,\ldots,\left| \mathcal{B} \right|-1\}$$

with boundary endpoints anchored at $\left( 0,0 \right)$ and $\left( L_{1},L_{2} \right)$. The resulting partition vectors define independent structural sub-problems for downstream divide-and-conquer superposition.

**Text S2. Mathematical Definition of Structural Similarity Metrics.**

*Root-Mean-Square Deviation (RMSD)*

The global spatial divergence of aligned atoms following optimal rigid-body superposition was measured by RMSD:

$$\mathrm{RMSD}=\sqrt{\frac{1}{L_{\mathrm{ali}}}\sum_{i=1}^{L_{\mathrm{ali}}} {d_{i}}^{2}}$$

*Distance Root-Mean-Square Deviation (dRMSD)*

Internal structural deformation independent of global spatial superposition was quantified using dRMSD:

$$dRMSD=\sqrt{\frac{2}{L_{\mathrm{ali}}(L_{\mathrm{ali}}-1)}\sum_{i=1}^{L_{\mathrm{ali}}-1} \sum_{j=i+1}^{L_{\mathrm{ali}}} {(d_{ij}^{\mathrm{query}}-d_{ij}^{\mathrm{target}})}^{2}}$$

where $d_{ij}^{\mathrm{query}}$ and $d_{ij}^{\mathrm{target}}$ represent the intra-molecular Euclidean distances between aligned atoms $i$ and $j$ within the query and target structures, i.e., the first and second structure in the aligned structure pair.

*Coverage*

The completeness of structure alignment was defined as:

$$\text{Coverage} = \frac{L_{\text{ali}}}{\min(L_{\text{query}},L_{\text{target}})}$$

**Text S3. Technical details on alignment evaluation of third-party tools.** To guarantee a fair and standardized benchmark, the TM-score, RMSD, and alignment coverage for all third-party tools were recalculated using the “se” program from the US-align software repository with the “-I” options. This program takes the output pairwise sequence alignments and superimposed structure pairs from different alignment algorithms (e.g., US-Flexalign, FATCAT and Matt) as input. The “se” program then reports TM-score, RMSD and coverage for the given aligned structures without structure re-superposition. The execution time was measured independently as end-to-end wall-clock time reported by the Linux command “time”, rather than using the internal runtime output by the original program. The specific details and operational settings for each tool are described below (assuming the aligned structures are Prot1/RNA1 and Prot2/RNA2):

- **FATCAT (“-m -t”):** The pairwise alignment file (.aln) was converted into FASTA format (aln.fasta, residues omitted in the .aln file were padded with "-" with reference to the original input PDB files), and the two superimposed structures (Prot1.pdb and Prot2.pdb) were separated from the output .opt.twist.pdb file. The alignment metrics were recalculated using "se Prot1.pdb Prot2.pdb -I aln.fasta -outfmt 2".
- **Matt (“-b”):** The two superimposed structures (Prot1.pdb and Prot2.pdb) were separated from the output _bent.pdb file. The alignment metrics were recalculated using "se Prot1.pdb Prot2.pdb -I _bent.fasta -outfmt 2".
- **DALI:** The pairwise sequence alignment from the top alignment block was extracted from the output file (mol1A.txt) and converted into FASTA format (aln.fasta). The optimal rotation matrix and translation vector were applied to the coordinates of Prot2.pdb to obtain the superimposed structure pair (Prot1.pdb and Prot2.pdb). The alignment metrics were recalculated using "se Prot1.pdb Prot2.pdb -I aln.fasta -outfmt 2".
- **CE:** The source code of CE was modified to directly output the pairwise sequence alignment (aln.fasta) and the superimposed structure pair (Prot1.pdb and Prot2.pdb). The alignment metrics were recalculated using "se Prot1.pdb Prot2.pdb -I aln.fasta -outfmt 2".
- **SHEBA:** The pairwise sequence alignment in FASTA format (aln.fasta) and the transformation matrix file (aln.trf) were generated using SHEBA with the "-fasta -x" options. The transformation matrix was then applied to Prot2.pdb using the "sheba -t" command to obtain the superimposed structure pair (Prot1.pdb and Prot2.pdb). The alignment metrics were recalculated using "se Prot1.pdb Prot2.pdb -I aln.fasta -outfmt 2".
- **RNAhugs (“--respect-order --threads 1”):** The pairwise alignment file (RNA2-residue-mapping.txt) was converted into FASTA format (aln.fasta, residues omitted in the .txt file were padded with "-" with reference to the original input PDB files). The alignment metrics were recalculated using "se RNA1.pdb RNA2-superimposed.pdb -I aln.fasta -outfmt 2".
- **ARTEMIS (“threads=1”):** The source code of ARTEMIS was modified to directly output the pairwise sequence alignment (aln.fasta), while disabling the graphical output to ensure accurate runtime measurements. The alignment metrics were recalculated using "se RNA1.pdb RNA2_to_RNA1.pdb -I aln.fasta -outfmt 2".
- **RMalign:** The pairwise sequence alignment was extracted from the standard output (stdout) and converted into FASTA format (aln.fasta), while the superimposed structure of RNA2 (RNA2.pdb) was directly generated using the "-o" option of RMalign. The alignment metrics were recalculated using "se RNA1.pdb RNA2.pdb -I aln.fasta -outfmt 2".

**Text S4. Construction of the FlexBench collection.** The FlexBench collection comprises three large-scale datasets covering three distinct contemporary scenarios: structural analogues detectable only by flexible alignment (PDB159, 159 pairs), simulated conformational transitions of long-chain proteins (LC301, 301 pairs), and large-scale predicted structures for homologous protein pairs (AFswiss2476, 2,476 pairs). The curation steps for each dataset are as follows:

- **PDB159:** The non-redundant PDB dataset from TM-search (1) was first clustered via Foldseek (2) with parameters “-c 0.95 -e 0.01 -s 7.5”. Pairwise alignments were performed using US-align to isolate pairs from the same clusters with initial TM-scores<0.6. These pairs were subsequently processed by BioEmu to sample different conformations. A subset of 159 pairs was curated, where at least one pair of BioEmu generated conformations from the two structures achieved TM-score>0.6, and the TM-score gain exceeds 0.1 (∆TM>0.1). Their experimental PDB structures (before BioEmu simulations) are used for US-Flexalign benchmark.
- **LC301:** long-chain protein structures with sequence lengths exceeding 1,000 amino acids were retrieved from the Protein Data Bank (PDB). Conformational sampling was executed using BioEmu (3). The native-BioEmu conformation structure pairs displaying initial rigid-body TM-scores<0.6 were selected as the benchmark pairs. For proteins with multiple candidates, only the pair with the lowest TM-score was retained.
- **AFswiss2476:** The AlphaFold models with high predicted model confidence ($\overline{\mathrm{pLDDT}}$>70) are retrieved from the AFDB (4) Swiss-Prot subset. The retrieved proteins were clustered using MMseqs2 (5) with parameters “-c 0.9 --min-seq-id 0.9 -s 7.5”. Structure pairs from the same sequence cluster and pronounced conformational differences (rigid-body TM-score<0.6) were extracted.

The empirical threshold of TM-score = 0.6 was adopted based on calibrations across both protein and RNA benchmark datasets (**Supplementary Figure S3**). While TM-scores were calculated by US-align when generating FlexBench, evaluations of selected structure pairs with other available rigid aligners confirmed that TM-scores of >97.5% of pairs remained below 0.6, with marginal exceedance in rare cases (**Supplementary Figure S4**). This cross-method consistency demonstrates that the 0.6 TM-score cutoff makes the dataset well-suited for flexible rather than rigid-body alignment.

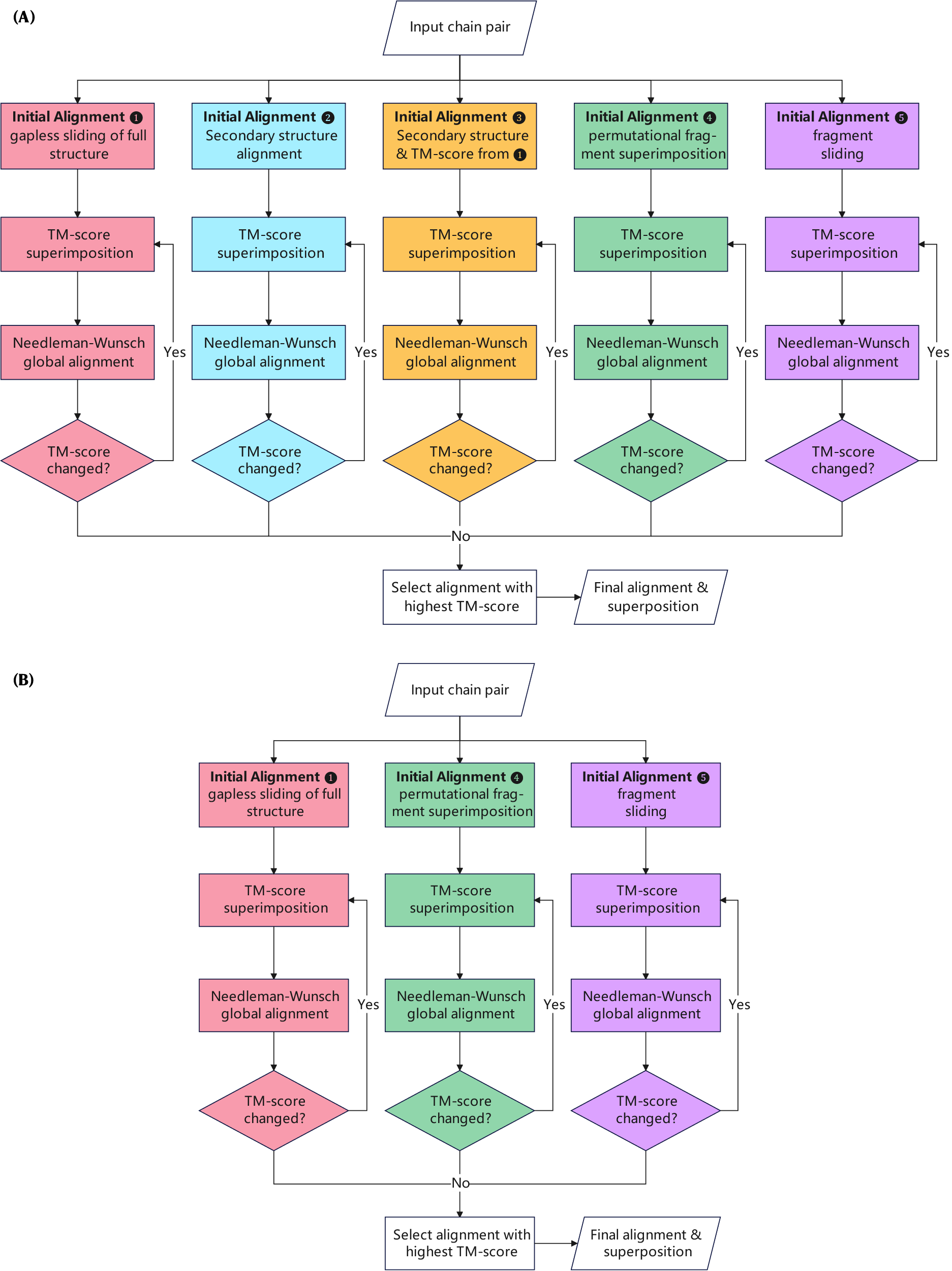
**Figure S1. Flowchart for the TM-align algorithm for rigid-body pairwise alignments implemented in US-Flexalign.** (A) Standard workflow with five sets of initial alignments. (B) Stripped-down workflow that ignores secondary structure assignment.

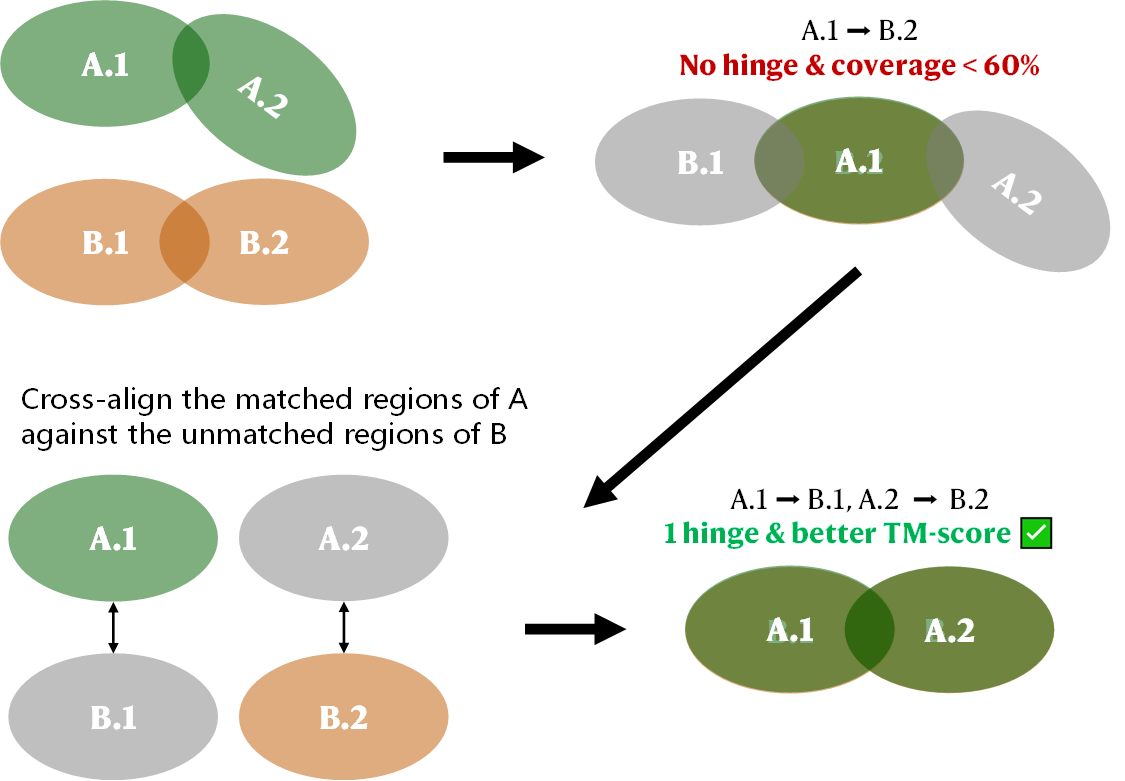
**Figure S2. Illustration of the fallback refinement mechanism.** When the initial alignment of structure A and B gets trapped in a local optimum (e.g., falsely matching domain A.1 to B.2), it results in low structural coverage (< 60%) and fails to identify any hinges. To rescue the unaligned domains (highlighted in grey), the algorithm triggers a fallback pass that cross-aligns the initially matched regions of one structure against the unmatched regions of the other. This cross-alignment step breaks the topological conflict, successfully recovering the true homologous domain pairs (A.1 to B.1 and A.2 to B.2), identifying the correct hinge point, and improving the final global TM-score.

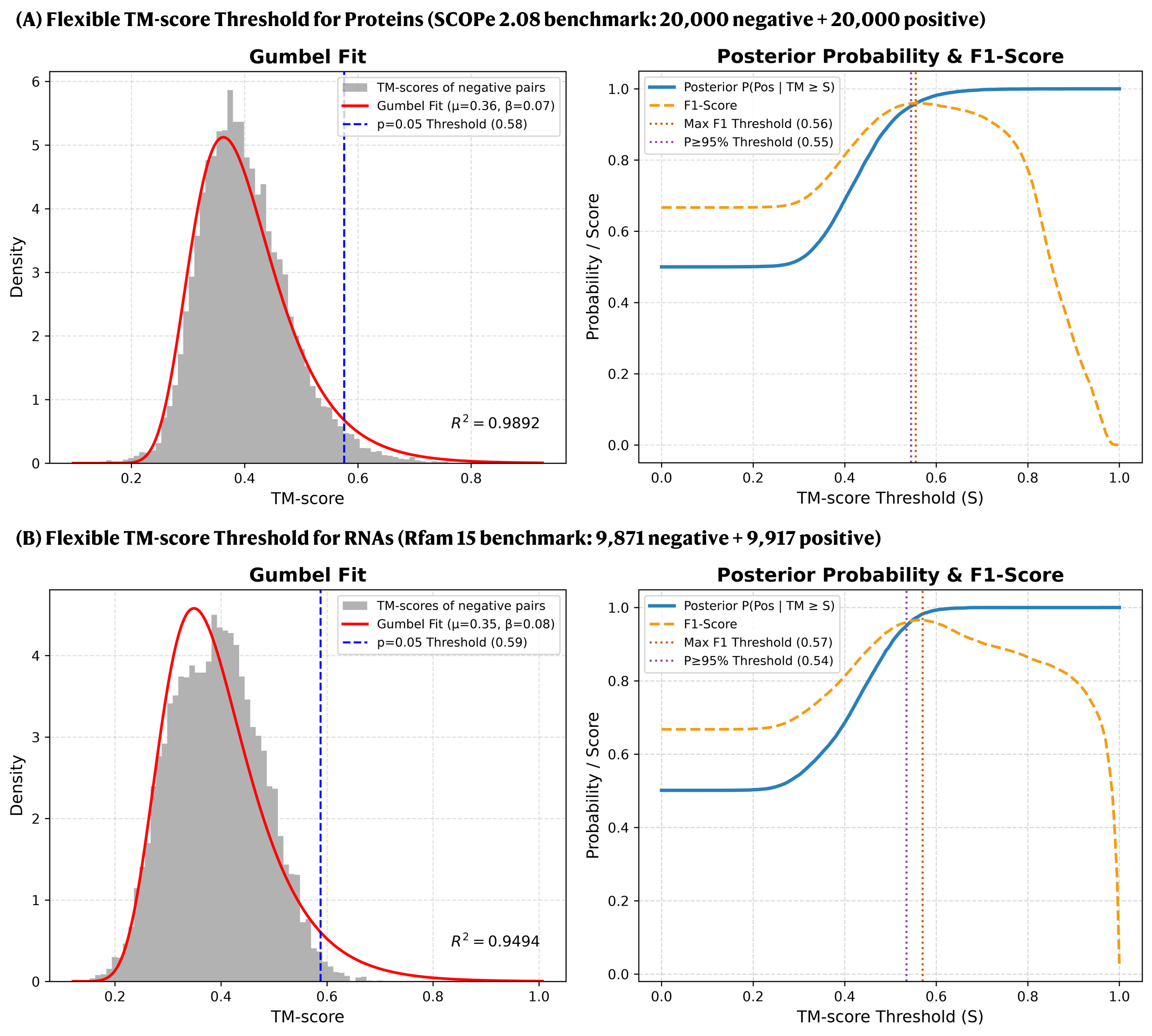
**Figure S3. Determination of TM-score thresholds to distinguish related versus non-related structure pairs in flexible structure alignment.** Pairwise flexible alignments were performed using US-Flexalign with parameters “-fast -hinge 5” for proteins and “-fast” for RNAs. (A) Protein benchmark evaluated on 20,000 positive (same family) and 20,000 negative (distinct folds) pairs from SCOPe 2.08. (B) RNA benchmark evaluated on 9,917 positive (same CLAN) and 9,871 negative (distinct CLANs) pairs from Rfam 15. Left panels: TM-score frequency distributions of negative control pairs (gray bars) fitted with extreme value (Gumbel) distributions (red solid curves; $\mu= 0.36, \beta= 0.07$ for proteins; $\mu= 0.35, \beta= 0.08$ for RNAs). Blue dashed lines indicate the empirical upper-tail significance thresholds at $p = 0.05$ (0.58 for proteins, 0.59 for RNAs). Right panels: Classification performance across the full benchmark datasets. Blue solid curves represent the posterior probability of benchmark-positive pairs ($P\left( \text{Pos} \mid\text{TM} \geq S \right)$), and orange dashed curves represent the F1-scores as a function of the TM-score threshold ($S$). Purple dotted vertical lines denote the thresholds corresponding to $\geq95\%$ posterior probability (0.55 for proteins, 0.54 for RNAs); red dotted vertical lines denote the thresholds achieving maximum F1-scores (0.56 for proteins, 0.57 for RNAs). Across both protein and RNA benchmarks, the derived decision boundaries consistently fall within a narrow range of 0.54–0.59. To establish a unified and conservative cutoff, an empirical threshold of TM-score = 0.6 was selected in this work.

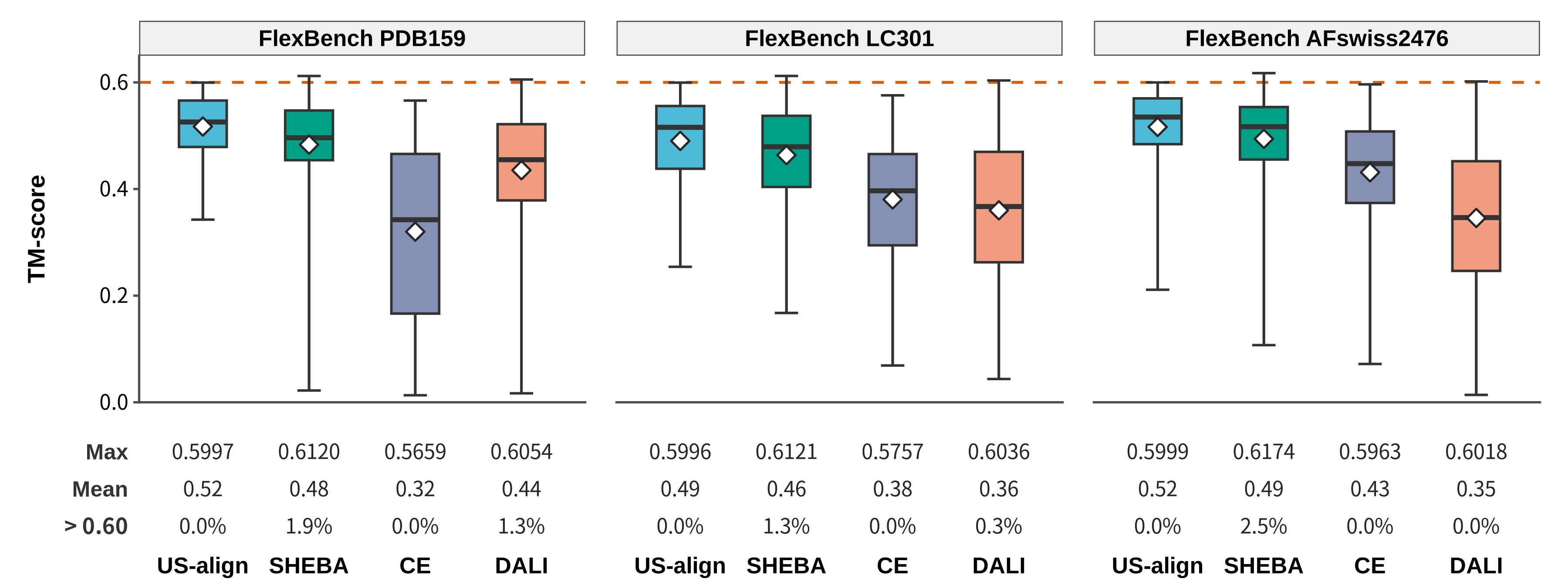
**Figure S4. TM-score distributions of rigid structure alignment tools on the FlexBench collection.** Distributions of TM-scores generated by US-align, SHEBA, CE, and DALI across the PDB159, LC301, and AFswiss2476 datasets. MATRAS and Cα-match, which were historically benchmarked in the RIPC dataset (Mayr et al., 2007), were not evaluated here because their standalone programs are not available. The orange dashed line denotes the $TM = 0.6$ cutoff. The table below lists the maximum score, the mean ($\bar{\mathrm{TM}}$) and percentage of pairs with $TM > 0.6$. White diamonds and black horizontal bars represent mean and median values, respectively; boxes denote the interquartile range and whiskers extend to min/max values.

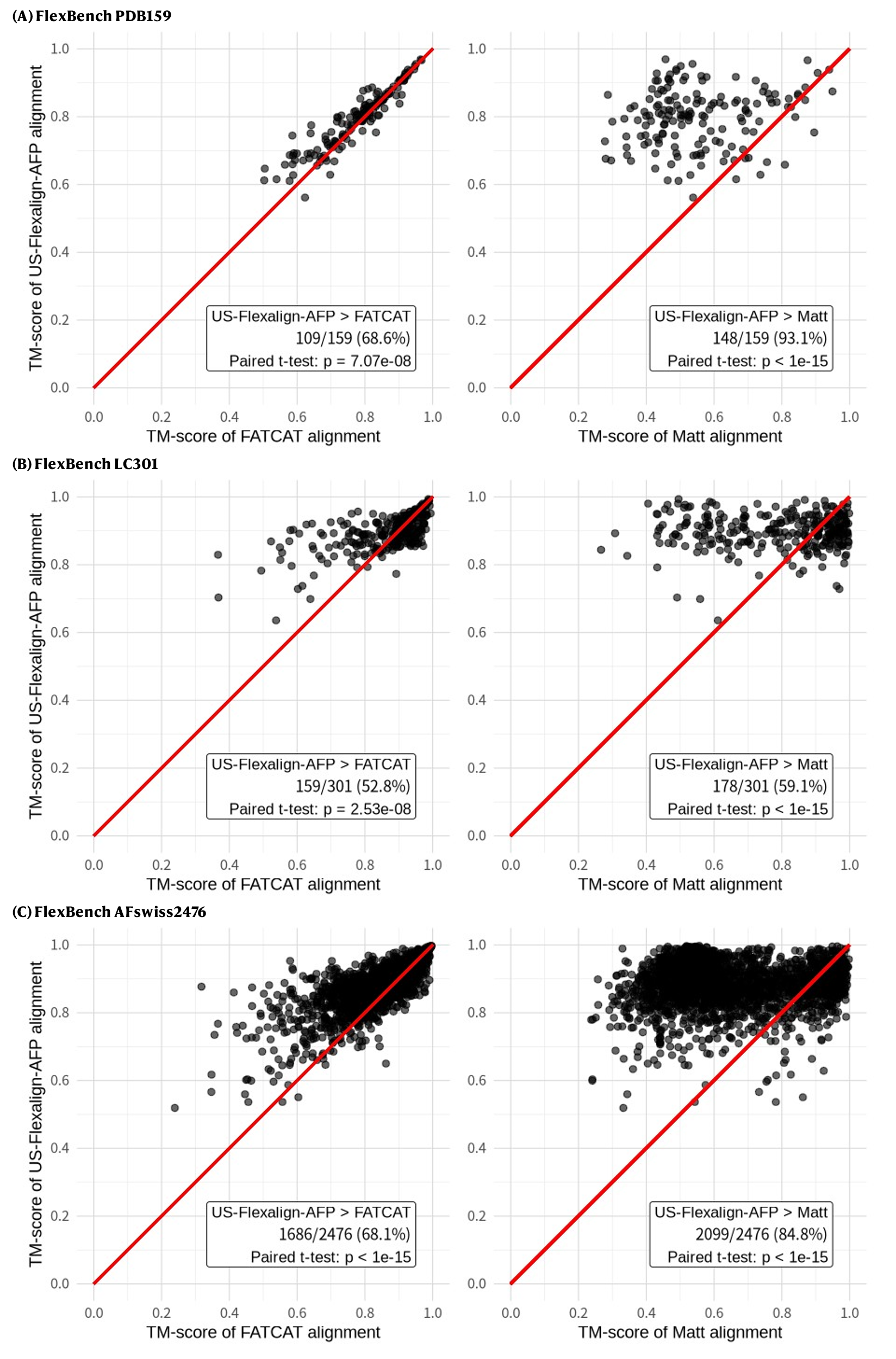

**Figure S5. Pairwise TM-score comparisons between US-Flexalign-AFP and baseline methods across the FlexBench collection.** Head-to-head scatter plots comparing TM-scores achieved by US-Flexalign-AFP (y-axis) against FATCAT (left column) and Matt (right column) across (A) PDB159, (B) LC301, and (C) AFswiss2476. Each point represents an individual protein structure pair. The red diagonal line denotes equal performance ($y = x$); points lying above this line indicate cases where US-Flexalign-AFP achieved a higher TM-score than the competing tool. Inset text boxes report the count and percentage of structural pairs where US-Flexalign-AFP outperformed the baseline, along with one-tailed paired $t$-test $p$-values.

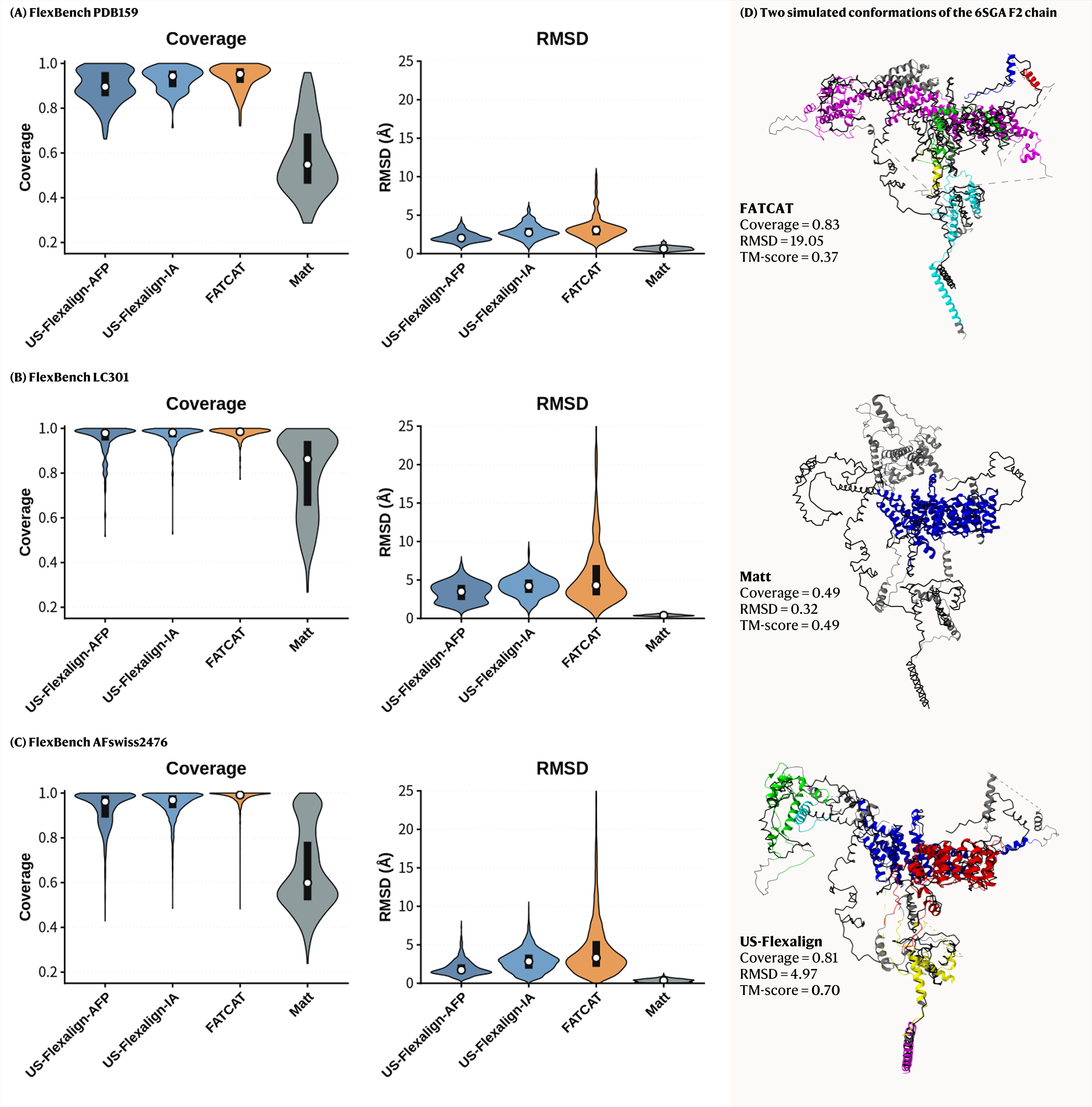
**Figure S6. Evaluation of flexible structure alignment methods via coverage and RMSD distributions, alongside a representative case study.** (A–C) Violin plots show the distributions of alignment coverage and RMSD for US-Flexalign-AFP, US-Flexalign-IA, FATCAT, and Matt on (A) PDB159, (B) LC301, and (C) AFswiss2476. White circles represent median values, and thick vertical black bars denote interquartile ranges. (D) A representative alignment example between two simulated conformations of the 6SGA F2 chain (mt-SAF2) (shown in colorful cartoon and black trace), illustrating structural superpositions generated by different methods with their corresponding coverage, RMSD and TM-score annotated.

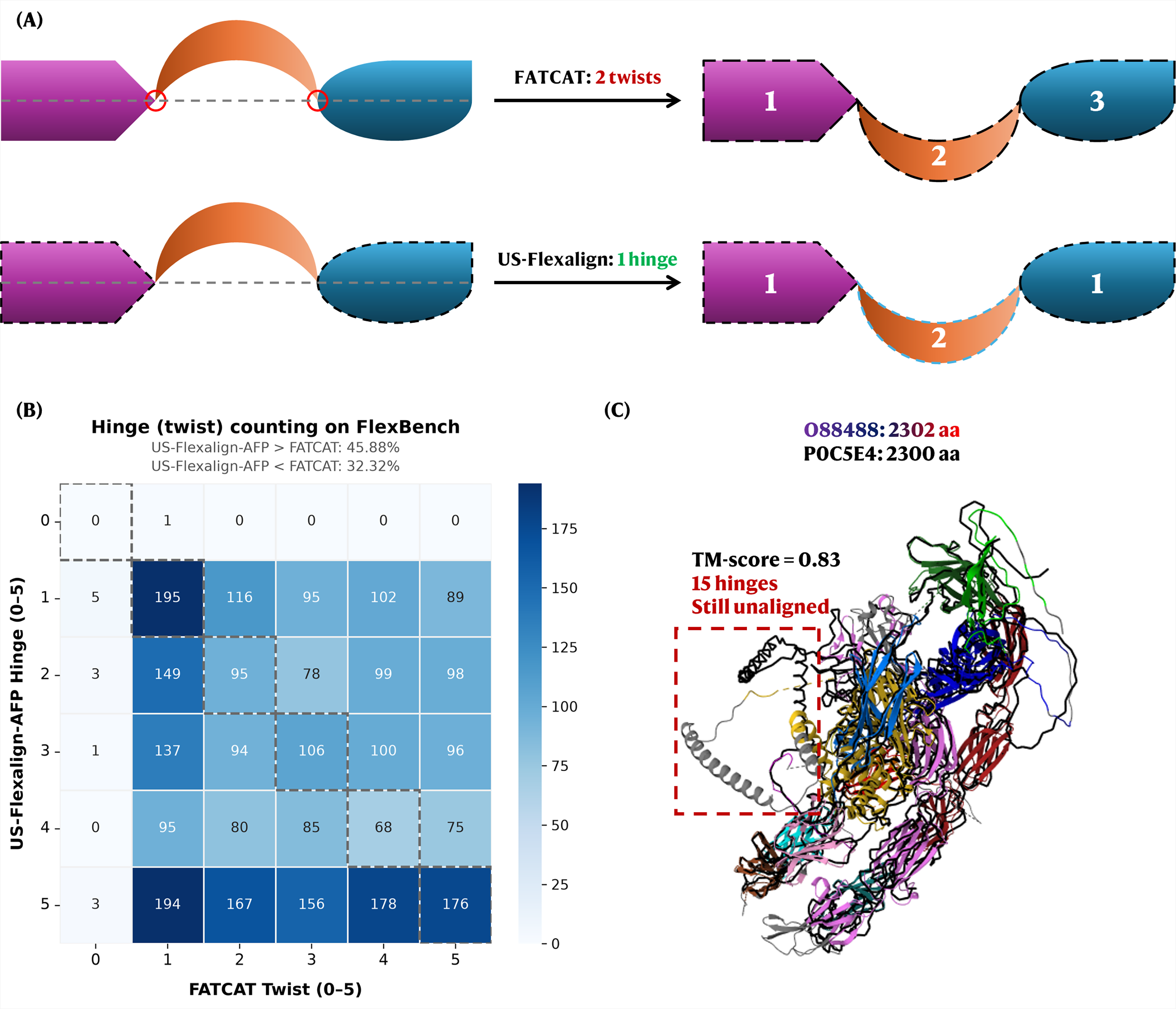
**Figure S7. Hinge characteristics of US-Flexalign.** (A) Schematic comparison of rigid block partitioning between FATCAT and US-Flexalign-IA for a localized loop inversion. Two flanking domains (purple and blue) maintain an identical relative spatial orientation (dashed baseline), while the intervening loop (orange) undergoes a localized inversion. (Top) FATCAT necessitates two twists (red open circles) to traverse the inverted loop, partitioning the structure into three distinct rigid blocks (labeled 1, 2, and 3) governed by three independent transformation matrices (2 twists). (Bottom) In US-Flexalign-IA, incremental alignment first captures the non-contiguous flanking domains as a unified rigid core sharing a single transformation matrix (both labeled as block 1, black dashed boundary). Subsequently, the inverted loop is aligned by introducing exactly one additional transformation matrix (block 2, cyan dashed boundary; 1 hinge). (B) Contingency table comparing the number of hinges (twists) assigned by US-Flexalign-AFP and FATCAT across pairs on FlexBench (hinge limits restricted to 0–5). Dashed grey boxes mark identical counts (ties). (C) Flexible alignment of two large proteins (O88488, 2,302 aa, shown in colorful cartoon; P0C5E4, 2,300 aa, black trace) using 15 hinges to reach a TM-score of 0.83, where peripheral regions still remain unaligned (red dashed box).

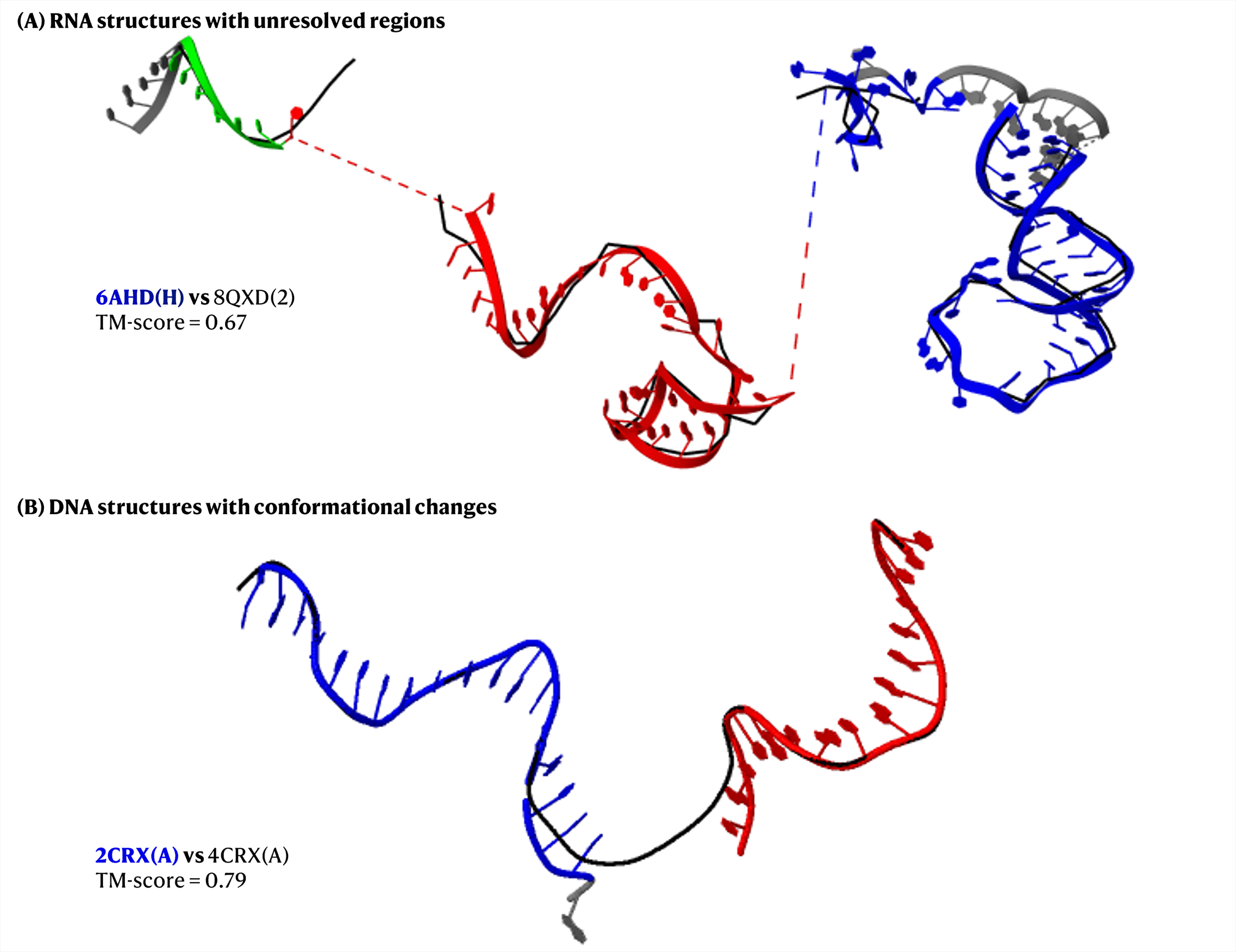

**Figure S8. Examples of US-Flexalign alignments of nucleic acid structures.** (A) An illustrative case highlighting US-Flexalign-IA's capacity to span unresolved backbone gaps (dashed lines) between 6AHD:H (colorful cartoon) and 8QXD:2 (black trace) (TM-score = 0.67). (B) Alignment of two DNA chains from Holliday junctions in different conformational states (2CRX:A, shown in colorful cartoon; 4CRX:A, black trace), yielding a TM-score of 0.79.

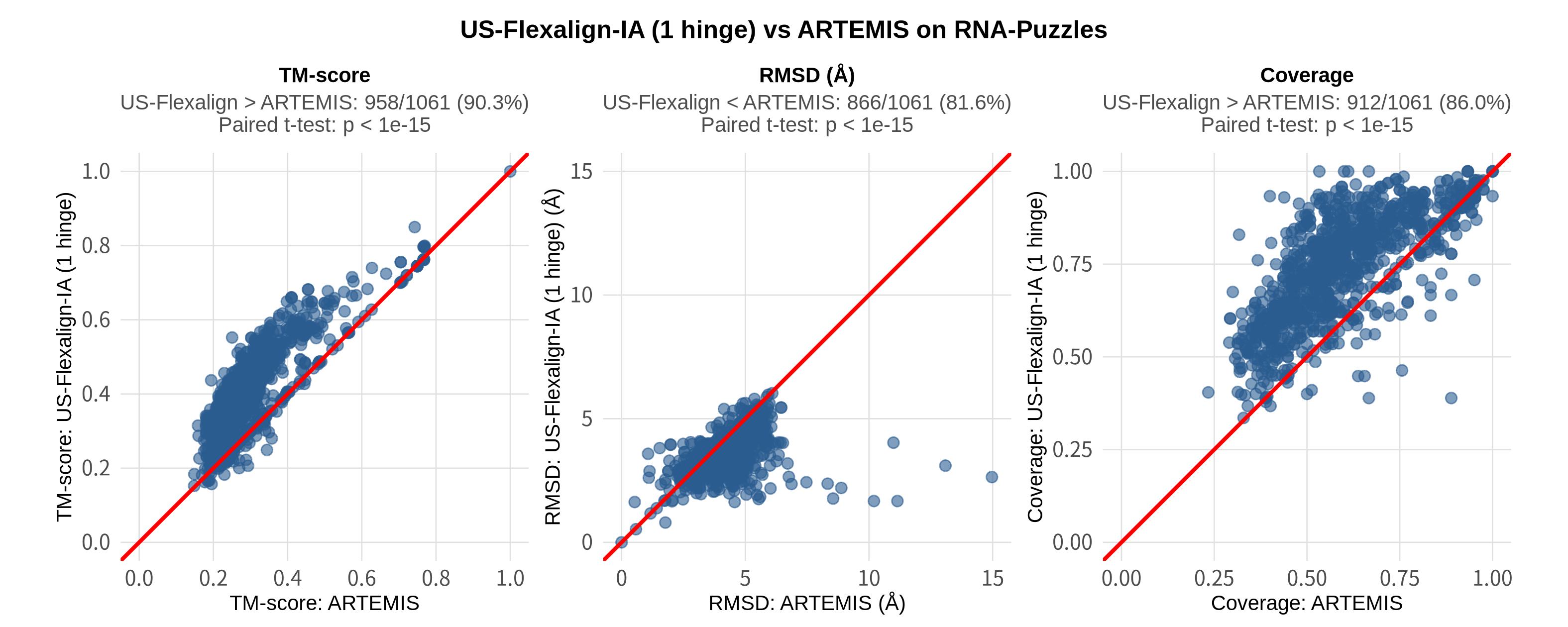
**Figure S9. Supplementary evaluations on RNA flexible structure alignment.** Benchmark showing that introducing a single hinge decisively surpasses rigid-body alignment: head-to-head comparison between single-hinge US-Flexalign-IA and ARTEMIS across 1,061 RNA-Puzzles pairs on TM-score, RMSD, and coverage. The red diagonal line denotes equal performance ($y = x$). One-tailed paired $t$-test $p$-values and win percentages are annotated above each panel.

**Table S1. Point-by-point comparison of implementation details between the original FATCAT and US-Flexalign-AFP.**

| **Core Module** | **FATCAT** | **US-Flexalign-AFP** |
| --- | --- | --- |
| **AFP Extraction** | Initial Aligned Fragment Pairs (AFPs) are relatively short (default length is typically 8). A theoretical upper-bound pruning condition is applied: candidate fragment pairs $\left( i, j \right)$ are ignored if $d_{\text{term}} < \text{0.3} \times\min\left( L_{1}, L_{2} \right)$, where $d_{\text{term}} = \min\left( i, j \right) + \min\left( L_{1} - i - 7, L_{2} - j - 8 \right) + 8$ represents the theoretical maximum alignment length passing through $\left( i, j \right)$. | AFP length is extended to 12. Prior to extraction, an incremental rigid-body alignment is executed as a baseline assessment; if the resulting TM-score reaches $\mathrm{TM}_{\mathrm{pass}}$ (default = 0.85), the calculation is terminated early to return the baseline alignment directly. The pruning condition is changed to $d_{\text{term}} < \text{TM}_{\text{base}} \times\min\left( L_{1}, L_{2} \right)$, where $d_{\text{term}} = \min\left( i, j \right) + \min\left( L_{1} - i - 11, L_{2} - j - 12 \right) + 12$. |
| **AFP Merging** | No collinear AFP merging was performed. | Collinear merging is re-enabled to achieve significant computational speed gains. To safely eliminate the chaining artifacts that previously prevented this, the dynamic programming gap penalty ($g_{p}$) was reformulated:  $g_{p}=\max(-0.5\cdot m_{\mathrm{gap}}-0.5\cdot m_{\mathrm{mis}},-7.5)$  In this formulation, $m_{\mathrm{gap}}=\max(0,\max(\Delta i,\Delta j))$ and $m_{\mathrm{mis}}=\max(0,\max(-\Delta i,-\Delta j))$ measure sequence separation and structural overlaps, respectively, where $\Delta i$ and $\Delta j$ represent the index distances between the current and previous AFPs along the two compared structures (indexed by $i$ and $j$). |
| **DP Chaining** | Spatial penalties were parameterized specifically for short AFPs. The maximum permitted number of twists was hardcoded as 5. | Spatial penalties are proportionally scaled to accommodate longer AFPs (e.g., the twist penalty is scaled to -37). The maximum number of hinges is now user-configurable via the '-hinge' option. |
| **Block Boundary Optimization** | Relies on a single parameter $\mathrm{RMSD}_{\mathrm{bad}}$ to evaluate and process candidate block boundaries. | The parameter is decoupled into two independent variables: $\mathrm{RMSD}_{\mathrm{bad}}$ and $\mathrm{RMSD}_{\mathrm{local}}$. A new specific threshold is introduced to decide whether to split or merge candidate blocks based on localized structural deviations. |
| **Rigid-body Realignment** | Generates blocks using a single parameter set ($\mathrm{RMSD}_{\mathrm{cut}}=3.0,\mathrm{RMSD}_{\mathrm{bad}}=4.0$) and applies conventional least-squares-based structural superposition directly on the initial sub-blocks. | Generates sub-blocks using dual parameter sets: a default set ($\mathrm{RMSD}_{\mathrm{cut}}=3.0,\mathrm{RMSD}_{\mathrm{bad}}=\mathrm{RMSD}_{\mathrm{local}}=4.0$) and a strict set ($\mathrm{RMSD}_{\mathrm{cut}}=2.0,\mathrm{RMSD}_{\mathrm{bad}}=3.0,\mathrm{RMSD}_{\mathrm{local}}=2.0$), where $\mathrm{RMSD}_{\mathrm{cut}}$ governs both the extraction and merging of AFPs.  Dynamically re-applies an incremental rigid-body alignment algorithm to each sub-block. Dynamically allocates remaining hinge budgets by prioritizing high-dRMSD blocks, and selects the final alignment based on the highest global TM-score. |
| **Performance Optimizations** | High computational overhead for distance queries; relies on conventional quaternion-based routines for RMSD and coordinate transformations. | Intra-chain distance matrices within a local 65-residue sliding window are precalculated, reducing distance query complexity for DP and dRMSD to $O(1)$. All coordinate transformations and RMSD calculations are replaced with an efficient Kabsch algorithm. |

**Table S2. Summary of 30 multi-domain protein targets selected from CASP14, CASP15, and CASP16.**

| **CASP** | **Domain number** | **Target** |
| --- | --- | --- |
| 14 | 2 | T1024, T1030, T1038 |
|  | 3 | T1050 |
| 15 | 2 | T1120, T1121, T1137s1, T1137s2, T1137s3, T1137s5, T1137s6, T1145, T1170 |
|  | 3 | T1137s4, T1157s1, T1157s2 |
| 16 | 2 | T1240, T1267s1, T1270, T1271s5, T1271s8, T1279, T1298 |
|  | 3 | T1218, T1269, T1295 |
|  | 4 | T1228v1, T1228v2, T1239v1, T1239v2 |

**Table S3. Performance evaluation of protein flexible structure alignment methods across the FlexBench collection.** Statistical distributions of TM-scores, including the mean and median, are reported for US-Flexalign-AFP, US-Flexalign-IA, FATCAT, and Matt across three FlexBench benchmark datasets (PDB159, LC301, and AFswiss2476). False negatives (FN) denote the number of structure pairs failing to achieve the universal flexible alignment threshold (TM-score < 0.6). Total execution runtime (Time) was benchmarked on the AFswiss2476 dataset using an Intel® Xeon® Gold 6149 processor. “-fast” denotes the accelerated execution mode of US-Flexalign variants (evaluated alongside default settings).

| **Methods** | **PDB159** | | | **LC301** | | | **AFswiss2476** | | | |
| --- | --- | --- | --- | --- | --- | --- | --- | --- | --- | --- |
|  | **Mean** | **Median** | **FN** | **Mean** | **Median** | **FN** | **Mean** | **Median** | **FN** | **Speed (s/pair)** |
| US-Flexalign-AFP | 0.80 | 0.80 | 1 | 0.90 | 0.90 | 0 | 0.89 | 0.89 | 9 | 5.3 |
| US-Flexalign-AFP -fast | 0.80 | 0.80 | 1 | 0.90 | 0.90 | 0 | 0.89 | 0.89 | 8 | 1.8 |
| US-Flexalign-IA | 0.77 | 0.78 | 3 | 0.88 | 0.89 | 4 | 0.85 | 0.87 | 74 | 4.3 |
| US-Flexalign-IA -fast | 0.77 | 0.79 | 6 | 0.88 | 0.89 | 4 | 0.85 | 0.87 | 66 | 1.2 |
| FATCAT | 0.78 | 0.80 | 13 | 0.87 | 0.91 | 12 | 0.86 | 0.88 | 75 | 7.6 |
| Matt | 0.56 | 0.53 | 108 | 0.79 | 0.86 | 59 | 0.64 | 0.59 | 1303 | 186.2 |

**Table S4. Statistical significance testing (p-values) of “-TMpass 1.00” versus other ablation configurations.** One-sided paired $t$-test $p$-values evaluating whether the “-TMpass 1.00” achieves a significantly higher mean TM-score than each corresponding algorithmic configuration across 2,936 structure pairs in the FlexBench dataset. All $p$-values are reported in scientific notation rounded to two decimal places.

| **Configuration** | **Mean TM-score** | **p-value** |
| --- | --- | --- |
| US-Flexalign-AFP (default) | 0.883 | 5.15E-07 |
| -TMpass 1.00 | 0.891 | * |
| -TMpass 1.00 -fast | 0.891 | 5.61E-01 |
| AFP length = 8 | 0.882 | 1.83E-09 |
| AFP length = 16 | 0.880 | 4.85E-11 |
| No strict parameter set | 0.877 | 9.89E-19 |
| No US-Flexalign-IA initialization | 0.884 | 8.38E-06 |
| No AFP merging | 0.886 | 1.25E-03 |
